# Interocular anti-correlation induces eye-specific domains throughout the macaque visual hierarchy

**DOI:** 10.64898/2026.12.14.773963

**Authors:** Sohrab Najafian, Vladimir K. Berezovskii, Michael J. Arcaro, Margaret S. Livingstone

## Abstract

Ocular dominance (OD) domains in primary visual cortex (V1) form through activity-dependent competition between inputs from the two eyes. Segregation into functional domains occurs beyond V1, not by ocular dominance, but by color, disparity and orientation in V2, disparity in V3, color and disparity in V4, and by object category in inferotemporal cortex (IT). These domains become progressively larger anatomically at successive stages of the visual hierarchy. It is not known whether the same activity-dependent sorting that builds OD domains in V1 also generates functional domains beyond V1, or why their anatomical scale increases along the visual hierarchy. To address these questions, we reared three macaques for their first postnatal year with each eye alternately occluded, so that only one eye viewed the environment at a time while both eyes received equal total exposure. If activity-dependent sorting operates beyond V1, this altered input should create eye-specific domains in areas where neurons are normally binocular. We assessed eye-specific organization anatomically by reconstructing cytochrome oxidase–stained cortex in three dimensions from serial sagittal sections spanning V1 through IT, and electrophysiologically, with chronic recordings from V2 through IT. In these animals, periodic eye-specific domains extended beyond layer 4C of V1, where OD segregation normally occurs, into the superficial layers of V1 and across extrastriate cortex, in V2, V3, V4 and IT. The spatial scale of these induced domains increased along the visual hierarchy, corresponding to each area’s characteristic modular architecture. A simple competitive-sorting model, in which the interaction scale at each stage is set by the receptive-field overlap of its converging inputs, reproduced the coarsening of eye-specific domains across the hierarchy and their orthogonal orientation relative to V2’s pre-existing stripe domains. These results show that activity-dependent competitive sorting operates throughout the ventral visual stream and that functional domains beyond V1, including even category domains in IT, could arise through the same mechanism that builds OD domains in V1.

## Introduction

Throughout the visual hierarchy, neurons with similar response properties cluster into repeating functional domains that tile each cortical area. These domains become progressively coarser at successive stages, from the fine ocular dominance (OD) stripes of primary visual cortex (V1) to the large category-selective domains of inferotemporal cortex (IT). How these domains arise during development, and whether a common mechanism governs their formation across such different anatomical scales, remains a fundamental question.

The best-understood case sits at V1, the very first stage of cortical processing, where inputs from the lateral geniculate nucleus (LGN) segregate by eye of origin into OD stripes in layer 4C (Hubel & Wiesel, 1977b; LeVay et al., 1985; M. Livingstone & Hubel, 1984). This segregation is driven by activity-dependent competition, in which correlated inputs from the same eye strengthen shared connections and are sorted into distinct cortical territories (Bear & Rittenhouse, 1999; Hebb, 1949; Keck et al., 2017; Najafian et al., 2019). Before birth, spontaneous retinal waves moving independently in each eye provide an initial segregating drive, so that OD domains are already present at birth (Horton & Hocking, 1996; Meister et al., 1991; Rakic, 1976). Postnatally, visual experience is normally balanced between the eyes, but imbalanced input during the critical period of the first several months can still dramatically alter OD organization in V1 (Horton & Hocking, 1997; Hubel & Wiesel, 1970, 1977b; Wong-Riley, 1979). OD domains are therefore the canonical example of a modular map sculpted by activity-dependent competition, in which the correlational structure of the inputs dictates how they segregate.

Beyond layer 4, neurons are normally binocular. The absence of eye-specific domains at later processing stages of the visual hierarchy is unlikely to reflect a lack of activity-dependent plasticity, because these stages remain modifiable by early experience (see below). Rather, they may have later critical periods, by which time the two eyes’ inputs have already converged and are correlated, which would favor binocular facilitation over competition. Experimentally induced strabismus partly addresses this possibility by decorrelating activity in the two eyes postnatally while leaving both eyes active simultaneously. Such manipulations increase monocularity in extrastriate areas V2 (Bi et al., 2011) and MT (Kiorpes et al., 1996), but usually result in amblyopia, and an imbalance between the two eyes. Furthermore face deprivation early in development prevents face domains from forming in IT (M. J. Arcaro et al., 2017), which indicates that activity-dependent plasticity also occurs in higher visual areas in the ventral stream. Yet, no study has tried to generate novel OD domain segregation along the entire ventral stream.

The clearest evidence that competition alone can generate novel eye-specific segregation where none normally exists comes from work in developing frogs (Constantine-Paton & Law, 1978). Constantine-Paton and Law (1978) transplanted a third eye onto tadpoles, and its fibers projected into the optic tectum, a structure that normally receives input from one eye only and has no ocular dominance organization. The transplanted and native inputs sorted into alternating eye-specific stripes, showing that competition between uncorrelated inputs is sufficient to build periodic eye-segregation structure where none normally exists, with no pre-existing template or dedicated genetic program.

These observations raise a broader possibility. The competition that sorts inputs by eye in V1 may not be special to V1 but may be one instance of a general developmental rule that operates wherever inputs converge. Because neurons converge over larger portions of the visual field at each successive stage, the same developmental rule acting locally could carve out progressively coarser domains, reproducing the increase in module scale from the fine stripes of V1 to the large domains of IT. If so, this would indicate that even the large category-selective domains of IT could form through the same activity-dependent competition that builds OD stripes, and their larger scale would follow from convergence rather than from any property intrinsic to IT. Whether a single such rule operates across the hierarchy, and whether it accounts for this coarsening of domain scale, have not been tested.

This hypothesis can be stated computationally. Self-organizing models generate OD domains from local center–surround competition (Erwin et al., 1995; Kohonen, 1982; Swindale, 1980; Von Der Malsburg, 1973). We previously showed that such a model, constrained by retinotopy, quantitatively reproduces both the layout and the diversity of OD patterns across individuals and species (Najafian et al., 2019, 2022). These models, however, were confined to V1. Here we ask whether increasing the interaction range at each cortical stage by successive input convergence, results in domains beyond V1 whose width grows along the hierarchy.

If plasticity persists longer in higher visual areas than in V1, decorrelating the normally correlated inputs from the two eyes during postnatal development could induce abnormal eye-specific domains in these areas. To test this, we reared macaques with goggles that alternately occluded the two eyes from birth through the first postnatal year, well beyond the critical period for V1 OD plasticity (Le Vay et al., 1980). Because only one eye viewed the environment at any moment, the two eyes’ input was anti-correlated. In contrast, manipulations such as strabismus only decorrelate the inputs while allowing both eyes to remain simultaneously active, producing conflicting images that result in diplopia. Alternating occlusion ensured equal cumulative exposure between eyes, avoiding the amblyopia associated with strabismus or monocular deprivation. In one animal, we then reconstructed OD stripes in three dimensions from cytochrome oxidase–stained cortex spanning V1 through IT, and in two others, we recorded eye-specific neuronal responses from V2 through IT. We compared both measures with normally reared controls and tested whether a computational model reproduced the scale and geometry of the induced domains.

## Methods

### Animals

All rhesus macaque (*Macaca mulatta)* procedures were reviewed and approved by the Harvard Medical School Institutional Animal Care and Use Committee (IACUC) and conformed to the U.S. National Institutes of Health *Guide for the Care and Use of Laboratory Animals*. All experimental animals wore goggles that alternately occluded the two eyes from birth through their first postnatal year, so the two eyes never received visual input at the same time (She et al., 2021). Control animals were reared under otherwise identical conditions without goggles, with normal binocular vision.

For the histological study, we used one experimental animal (monkey C) and one normally reared control (monkey U). Monkey C wore a lightweight helmet fitted with a pair of liquid-crystal shutters, one over each eye, driven by a coin-cell battery-powered circuit. The shutters alternated every 10 s (0.1 Hz), so one eye viewed the environment while the other was occluded. We chose the 10-s interval because it allowed the animal to make on average several saccades, and acquire a coherent sample of visual input through one eye before the input switched to the other eye.

For the electrophysiological study, we used two experimental animals (monkeys Ca and F) and one normally reared control (monkey P). Monkeys Ca and F were reared on a simpler daily schedule. The goggles of these monkeys had an opaque occluder over one eye, and the occluded eye alternated daily. As with the shutter paradigm, cumulative input stayed balanced between the eyes over the rearing period, thus avoiding amblyopia.

### Histological Tissue Preparation

Following the one-year rearing period, one eye of each histology animal (monkeys C and U) was injected with tetrodotoxin (TTX; 0.01 ml of 4.7 mM TTX per injection, repeated every 3 days for two weeks) to silence retinal activity, so that cortex driven by the active eye would differ metabolically from cortex driven by the silenced eye. After three weeks, animals were deeply anesthetized, euthanized with pentothal, and immediately perfused with phosphate-buffered saline followed by fresh 4% paraformaldehyde. Each hemisphere was cut into sagittal sections of 70 µm thickness on a freezing microtome, yielding approximately 300 serial sections per hemisphere. Because staining intensity can vary from section to section, we cut in the sagittal plane so that each section spans the posterior-to-anterior extent of the ventral visual pathway, from V1 through IT, within individual sections. Areas at different stages of the hierarchy could therefore be compared within the same section, under identical staining conditions. All sections were processed for cytochrome oxidase (CO) histochemistry following standard protocols (M. J. Arcaro et al., 2020; Oishi et al., 2024, 2026; Wong-Riley, 1979). CO staining intensity reflects chronic metabolic activity, so cortex driven by the active eye stains darker than cortex driven by the silenced eye. Stained sections were digitized using a VS1210 Whole Slide Scanner at the Harvard Neurobiology Imaging Facility at 3 µm per pixel, then downsampled to 70 µm isotropic resolution for volumetric analysis.

### Histological Image Processing Pipeline

We developed a MATLAB pipeline to convert serial CO-stained sections into binarized maps and project them onto a cortical surface (Figure 1). In brief, digitized sections were co-registered to their neighboring sections and stacked into a three-dimensional histological volume for each hemisphere (Fig. 1b). Each visual area was then segmented and flattened, and its CO pattern was binarized, and the resulting maps were registered to a standard MRI template and projected onto cortical surfaces. Each step is described below in detail.

**Figure 1.**
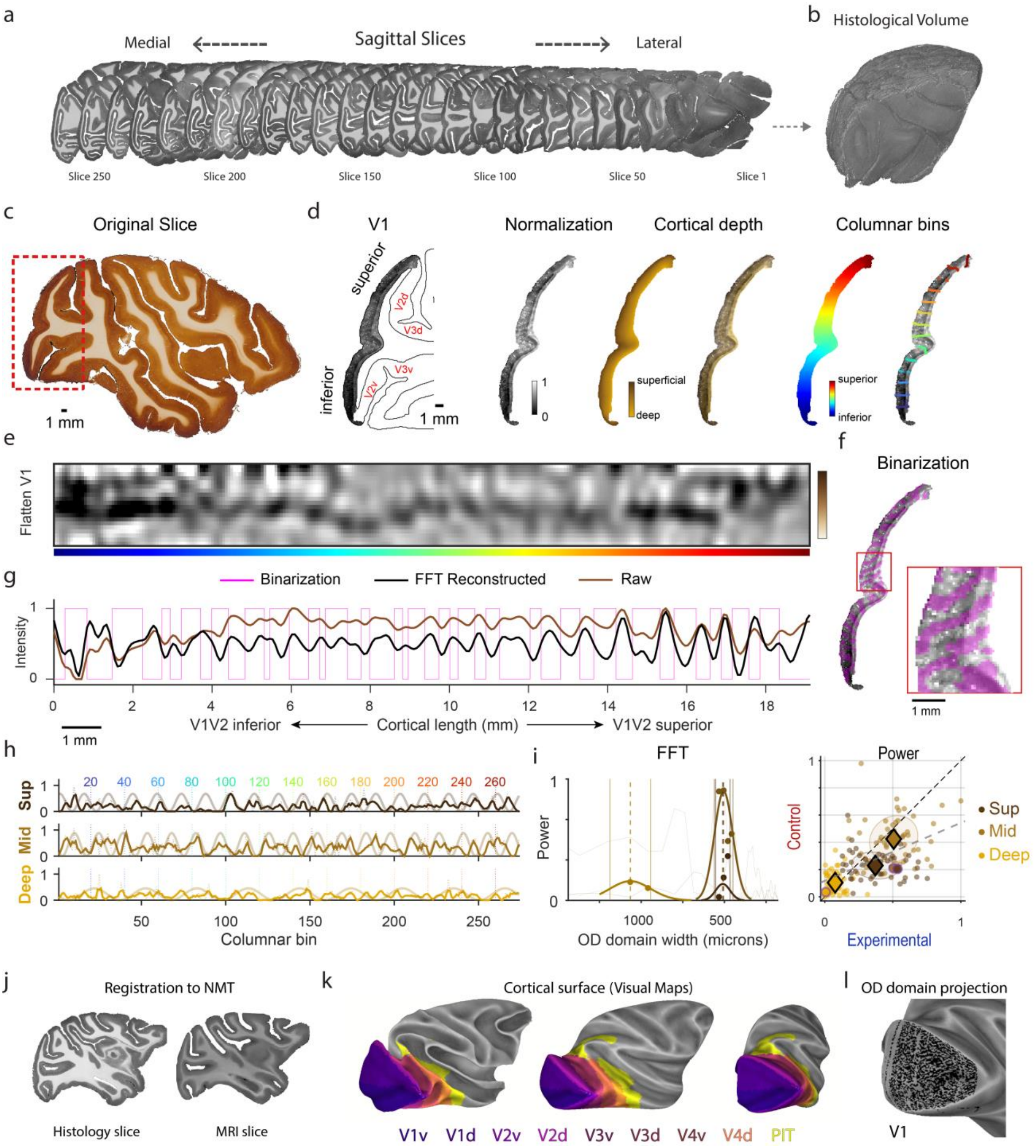
Histological pipeline for reconstructing and mapping ocular dominance organization across the macaque visual hierarchy. (a) Serial sagittal cytochrome-oxidase (CO)-stained sections spanning the medial-to-lateral extent of visual cortex. (b) Registered sections stacked to reconstruct a three-dimensional histological volume. (c) Original section from the experimental monkey C; red dashed box marks the posterior region analyzed in (d). Scale bar, 1 mm. (d) Per-slice V1 processing: area segmentation, intensity normalization (0–1), equi-volumetric cortical-depth map (deep to superficial), and columnar bins along the cortical length (color: inferior to superior), with bin boundaries overlaid. Scale bar, 1 mm. (e) V1 flattened along its length, revealing periodic OD modulation. (f) binarized OD domains (magenta) overlaid on the isolated V1, with a magnified inset (red box). (g) CO intensity along the cortical length: raw (brown), FFT-reconstructed (black), and binarized (magenta). (h) Depth-resolved segment profiles for the superficial (Sup), middle (Mid), and deep (Deep) bands of the section in (d–g). Dark trace = detrended CO intensity per band, light trace = band-pass reconstruction, dotted lines/colored numbers = columnar-bin index. (i) Left: OD-band FFT power spectra as a function of domain width (λ/2) for the three depth bands. Right: per-section OD-band power in the experimental versus matched control sections for the three depth bands. (j) Adjacent CO-stained histological (left) and MRI (right) sections used for registration to the NIMH Macaque Template (NMT). (k) Visual-area parcellation projected onto the reconstructed cortical surface. (l) Binarized V1 OD pattern projected onto the surface.

#### 2D slice-by-slice registration

To bring each histological section into a common anatomical frame, we used a two-stage registration. First, each CO-stained sagittal slice was affinely registered to its corresponding sagittal plane in the NIMH Macaque (NMT) template (Seidlitz et al., 2018), fixing its global position and scale in template coordinates. This global anchoring gave the stack a consistent reference and prevented the subsequent local warping from distorting the overall 3D geometry of the brain. Second, we refined the alignment between neighboring slides with a manual, landmark-based nonlinear registration. Starting from a section near the middle of the stack, we registered its two immediate neighbors, one medial and one lateral, to it. We then used each newly aligned section as the target for the next section, proceeding outward in both directions until the full stack was aligned. For each pair of sections, we placed approximately 50 control points along the gray/white-matter border using cpselect (MATLAB). We concentrated these points over the posterior visual areas and IT and sampled the rest of the cortex more sparsely to constrain the global fit. From each set of paired points, we estimated a mesh-based nonlinear transform and warped the moving slice into register with its target, yielding the aligned slice stack used for volumetric reconstruction.

#### Segmentation

On each section, we identified visual areas V1, V2, V3, V4, and IT by cross-referencing each section with atlas labels of the registered retinotopic template (M. J. Arcaro & Livingstone, 2017; Liu et al., 2026). We extracted each area as a separate segment of cortex for analysis (Fig. 1c, d, Fig. 2a, Supplementary Fig. 4). Each segment went through the same per-section analysis (Fig. 1d, illustrated for V1). We first segmented cortical gray matter between the white matter and the pial surface, then isolated the target area. Next, we normalized staining intensity. CO staining intensity varies for reasons unrelated to metabolic activity, including uneven section thickness around the nominal 70-µm thickness and differences in incubation, staining batch, reagent penetration and fixation. These artifacts produce coarse gradients that span distances much larger than eye-specific domains. We therefore rescaled intensities in each section to a common range, removing differences between sections, and later removed gradients within sections by detrending and band-pass filtering (see V1 flattening). Each gray-matter voxel was assigned to one of 20 equivolumetric cortical-depths using LAYNII (Huber et al., 2021), and these depths were grouped into superficial, middle, and deep compartments for depth-resolved analysis. Finally, we assigned each grey-matter voxel a tangential position by propagating geodesic distances along the cortical surface segment from a manually defined reference boundary. We discretized these distances into columnar bins, each ∼70 µm wide along the surface and spanning the full cortical depth from pia to white matter (Fig. 1d, right). Columnar bins are units of tangential position, not functional columns; they form the tangential axis of all flattened depth × position maps. We then transformed the curved cortical sheet using columnar bins into tangential axis perpendicular to the laminar axis (Fig. 1d).

**Figure 2.**
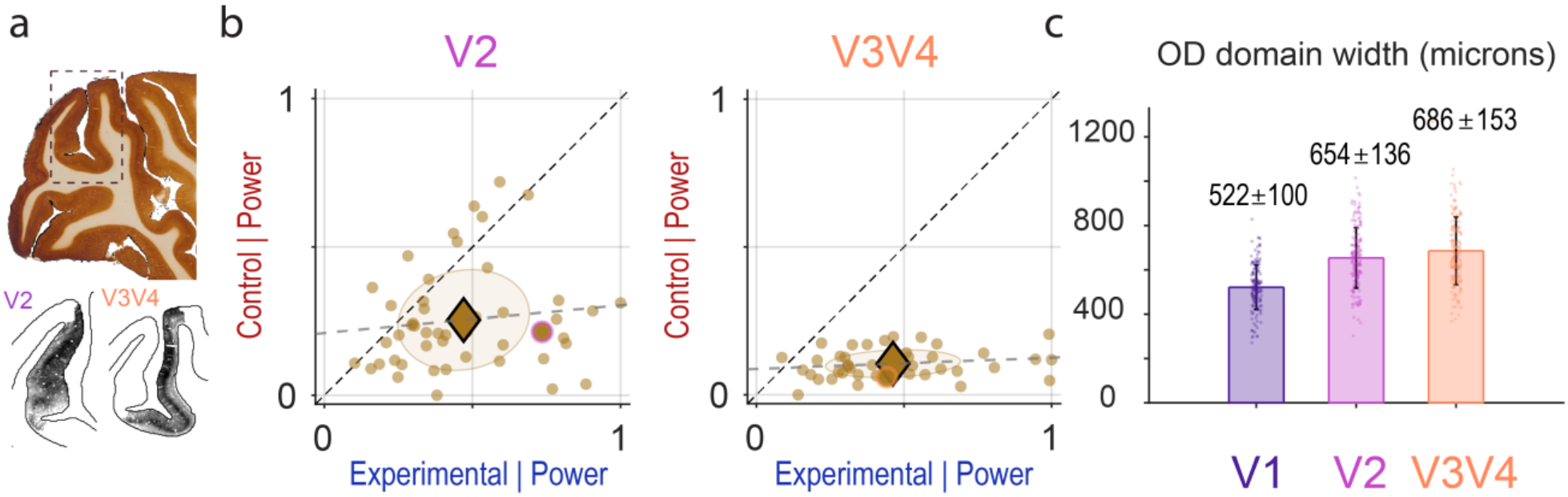
Induced ocular-dominance modulation extends beyond V1 and coarsens along the visual hierarchy. (a) Sagittal section showing the region of interest (dashed box) and outlines of the analyzed cortical strips in V2 and V3/V4. (b) Length-normalized OD-band power in matched sections of the experimental (x-axis) versus control (y-axis) hemispheres for V2 and V3/V4. Each tan dot is one section pair; diamond, mean; shaded ellipse, ±1 SD; colored circle, example sections in supplementary figure 4; gray dashed line, linear fit; black dashed line, unity. In both areas the distributions fall below the unity line, indicating stronger periodic modulation in the experimental animal, most pronounced in V3/V4. (c) Domain width (peak wavelength/2) in the experimental animal across areas (mean ± SD across sections; dots, individual sections), consistent with progressive coarsening of ocular dominance pattern periodicity along the visual hierarchy.

#### V1 Flattening and band pass-filtering

At each tangential position, we averaged CO intensity across cortical depth, giving an intensity profile along the length of V1 (Fig. 1e; Fig. 1g, brown). In this profile, periodic CO modulation rides on lower-frequency staining gradients. We isolated the periodic component by band-pass filtering the profile between wavelengths of 400–2,500 µm (Fig. 1g, black). We then binarized the filtered profile relative to its local mean, dividing it into alternative CO-dark and CO-pale regions (Fig. 1g, magenta). The same band was used for the per-section analyses of all areas (V1, V2, V3/V4). The lower wavelength limit removes high-frequency variability from staining, sectioning and registration. The upper limit removes coarse CO variation unrelated to ocular dominance, such as architectonic differences within and between areas (Oishi et al., 2024; 2026).

#### 3D Volume registration

To place the CO maps in anatomical space, we stacked the per-section binarized maps (Fig. 1f) into a single three-dimensional volume. We then registered this volume to the NMT template, first with a linear mesh-based warping algorithm in 3D Slicer (Fedorov et al., 2012) followed by nonlinear registration using ANTs (antsRegistrationSyN; Avants et al., 2008, 2011), bringing the two volumes into correspondence (Fig. 1j). The final volumes had 70-um and 250-µm isotropic resolution. We then projected both the grayscale histology and the binarized CO maps onto the cortical surface using AFNI/SUMA (Saad & Reynolds, 2012), across atlas-defined areas spanning V1–V4 and IT (Fig. 1k). As a check, we confirmed that the V1 projection reproduced the canonical alternating OD pattern in the middle layers (Fig. 1l), before applying the pipeline to areas that normally lack OD domains.

#### Depth-by-position maps and spectral quantification

For each sagittal section, each area segment (V1, V2, V3/V4) was resampled onto a rectangular grid of cortical depth by tangential position, spanning the full extent of the area, with 20 equivolumetric depth rows. Each map was detrended to remove low-frequency staining gradients, then binarized with an adaptive threshold for each row (row mean − 0.90 × SD) to separate CO-dark from CO-pale regions. To avoid artifacts at the pial and white-matter boundaries, depth analyses excluded the outermost 10% of rows nearest each surface.

To compare eye-specific modulation across animals and areas, CO-band power was computed independently for every sagittal section of each area (V1, V2, V3/V4). A 1D FFT was computed along the tangential axis of each depth row, and spectral energy was integrated over the OD band (see V1 flattening). Because spectral power scales with segment length, per-row power was normalized by the number of tangential columnar bins in the segment (length-normalized power). For the all-depth summary (Fig. 2b), length-normalized power was averaged across all retained depth rows; for the depth-band summary (Fig. 1i), rows were averaged within the deep, middle, and superficial bands. To place both animals on a common axis, per-section values were divided by the joint maximum across the two animals within each area, mapping power to the interval [0, 1]. Matched sections of the two animals were compared with two-sided Wilcoxon signed-rank tests, and p-values were Bonferroni-corrected (multiplied by the number of comparisons) across the three depth bands (Fig. 1i). Because histological data were obtained from one experimental and one control animal, these section-level comparisons quantify the consistency of differences across sampled cortical locations within the two animals, rather than variability across animals. Neighboring sections are spatially correlated, so the reported p-values should not be interpreted as evidence of a population-level rearing effect.

#### Ocular-dominance domain width estimation

For each section, hemisphere, and depth band, we identified the dominant peak of the tangential power spectrum as the highest-power local maximum with wavelength (λ) inside the OD band (see V1 flattening). Widths for V1, V2 and V3/V4 came from this analysis; IT width came from the flattened-map analysis. Because λ spans one full cycle, comprising one left-eye and one right-eye domain, single-eye domain width was estimated as λ/2. Per-section width was the average of the three band estimates, each weighted by its share of the 20 equivolumetric depth rows (deep, 5 rows; middle, 9; superficial, 6; weights 0.25/0.45/0.30). Sections from both hemispheres were pooled (Fig. 2c).

#### Directional FFT analysis of flattened maps

The per-section spectra measure periodicity along one axis only, making it difficult to distinguish an induced pattern from existing domain architecture. We therefore measured the orientation of periodic structure in two-dimensional maps assembled across sections. V2 contains coarse CO stripes, unrelated to ocular dominance, that run perpendicular to the V1/V2 border (Hubel & Livingstone, 1987), and any induced pattern must be distinguished from them. Induced domains that form within these existing stripes are expected to run orthogonal to them, parallel to the border (see Two-feature co-sorting model). We therefore segregated periodic structures by their orientation relative to the V1/V2 border. For V2, V3/V4 and IT, we analyzed the flattened, detrended map assembled across sections. To avoid boundary artifacts, analysis of the flattened, detrended layer map was restricted to a fixed rectangular window corresponding to the largest axis-aligned rectangle fitting entirely within tissue. This same window was used for the deep, mid and superficial depth bins. The 2D power spectrum of the windowed map was computed and separated into two directional components according to the orientation of the stripes they represent: a native component, with stripes running perpendicular to the V1/V2 border like V2’s thick and thin stripes (T), and an orthogonal component, with stripes running orthogonal to the native stripes and therefore parallel to the V1/V2 border (||). For two-dimensional maps assembled across sections, we used 400–5,000 µm; 0.2–2.5 cycles/mm, the same for V2, V3/V4 and IT. The upper limit was extended because these maps span a larger cortical extent in 2D space. The same 2D band was applied to all three areas, so differences in peak wavelength between areas do not reflect differences in the analysis band.

#### Orthogonality of induced and native components

To test whether the induced component ran orthogonal to native stripes, we measured the angles at which their borders crossed, using the local orthogonality index (OI) defined for the model (Two-feature co-sorting model). For each depth band, the orthogonal and native components were reconstructed from their dominant spectral peaks and binarized as in Fig. 3i. Domain borders were traced at several distances from each binarized border, and θ was taken as the acute angle between the two components’ borders at every crossing; OI = −⟨cos 2θ⟩. Crossings near the edge of the analysis window were excluded, both animals were analyzed in windows of equal size, and OI was compared at equal numbers of crossings. We also computed the spectral orthogonality measure used for the model, the ratio of in-band power in wedges centered on the two directions. The orthogonal component carried more power in the experimental than in the control animal, but in both animals total power was dominated by the native-stripe direction, so the ratio did not separate the animals, and we report the local OI instead. In IT, the analysis window spans few sagittal sections, so the across-section component was poorly sampled. As an exploratory test, we replaced it with synthetic stripes parallel to the long axis of the window and measured the crossing angles of the dominant IT component with these stripes, as above. This showed a marginal preference for orthogonal crossings in the experimental animal relative to the control. Because so few sections pass through IT, this measure is not comparable to those in V2 and V3/V4 and is not reported further.

**Figure 3.**
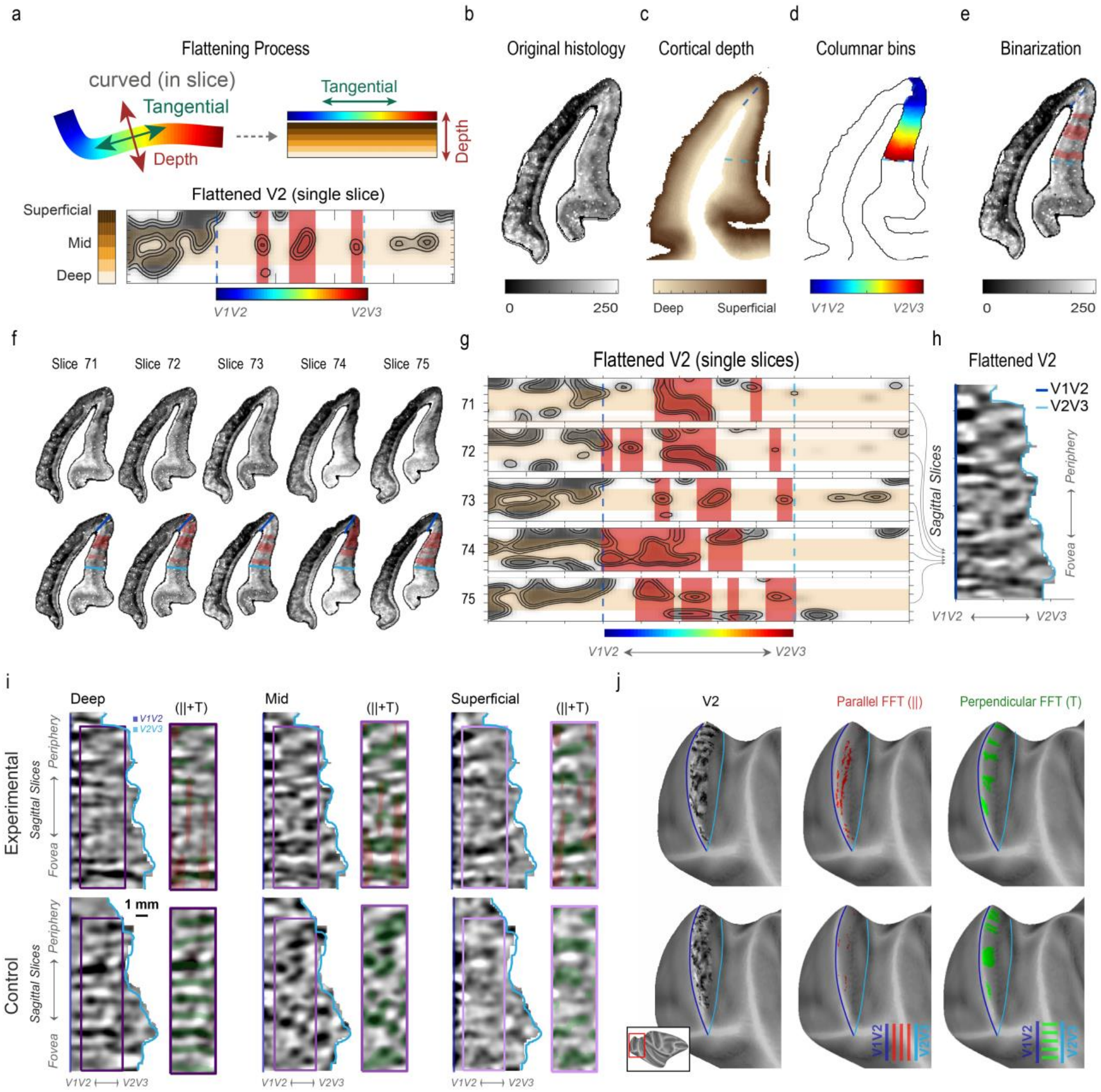
Flattening of V2 to reveal ocular dominance pattern. (a) Flattening scheme. The curved V2 area within a section (left) is resampled along its tangential (along-cortex) and depth (pia-to-white-matter) axes and unrolled into a rectangular strip. Bottom: the resulting flattened V2 area, with cortical depth (superficial–mid–deep) on the vertical axis and tangential position running from the V1/V2 border (V1V2) to the V2/V3 border (V2V3) on the horizontal axis (color bar). Contours show the flattened grayscale intensity pattern, red bands mark the binarized ocular-dominance domains, and blue dashed lines indicate the V1/V2 and V2/V3 borders. Shaded brown area shows mid layers. (b) Original histology of the V2 region from a single section (grayscale intensity, 0–250). (c) Cortical-depth map of the same region (deep to superficial). (d) Columnar-bin (tangential-position) map of the V2, colored from the V1/V2 border to the V2/V3 border. (e) Histology with the binarized ocular-dominance pattern overlaid (red) on the V2; blue dashed lines mark the area borders. (f) The V2 region across five adjacent sagittal sections (Slices 71–75): original histology (top) and histology with the overlaid OD domains (bottom). (g) Flattened V2 area for the same sections (71–75) stacked across the sagittal series; each runs tangentially from V1V2 to V2V3 (color bar), with iso-intensity contours and red OD bands as in (a) and blue dashed area borders. The sagittal-slice stacking axis is indicated on the right. (h) Composite flattened two-dimensional ocular-dominance map of V2 assembled across sections (averages across all depths), with the tangential axis running from V1V2 to V2V3 and the orthogonal (across-slice) axis corresponding to the foveal-to-peripheral retinotopic gradient. (i, j) FFT analysis of ocular-dominance (OD) periodicity in V2. Experimental (top) vs normally reared control (bottom), left hemisphere.(i) Flattened V2 region for the deep, mid, and superficial layers, with the V1V2 and V2V3 borders overlaid (scale bar, 1 mm). Beside each map, the dominant parallel (||, red) and perpendicular (T, green) Fourier components within the analysis window (colored box) are shown as binarized inverse-FFT reconstructions overlaid on the grayscale map. Axes: sagittal slices (periphery– fovea) × cortical position (V1V2–V2V3). (j) Parallel (red) and perpendicular (green) components back-projected onto the V2 surface (grayscale CO map). Inset: V2 location on the surface.

#### Back-projection of OD pattern

To visualize each directional component on the cortical surface, we isolated its dominant peak with a band-pass filter in the 2D Fourier domain and inverse-transformed the filtered spectrum, giving a banded reconstruction in flattened-map coordinates. This gave two maps, one for the orthogonal component and one for the native component. Each component map was back-projected from flattened-map coordinates to the original histological volume by inverting the flattening transform, which reassigned every flattened-map pixel to its source voxel(s). The volume was then registered to the NMT using the ANTs transform described above and projected onto the cortical surface.

#### Visualization of ocular dominance domains

To visualize CO modulation across cortical depth in V1, we first masked the gray matter in each section with multi-level Otsu thresholding and shifted the mean of each color channel to that of the control animal (monkey U). This aligned the channel means but not the shapes of their distributions (Supplementary Fig. 2b). We then applied a non-monotonic, W-shaped transfer curve (Photoshop .acv) that maps narrow ranges of CO intensity onto alternating output levels (Supplementary Fig. 2). The curve preserves pixel positions but substantially reshapes intensity structure, so it was used for display only, and all quantitative analyses used untransformed images. The curve was tuned by hand on the experimental animal (monkey C) and applied unchanged to the control. Because it was optimized for monkey C’s intensity range, the absence of banding in the control is illustrative only. The statistical comparison between animals rests on the spectral analyses (Fig. 1i).

#### Coherence metrics

IT required a different measure of periodicity because of its sampling geometry. segmented IT spans a narrow medial-to-lateral extent (Supplementary Fig. 9 vs. Fig. 3i and Supplementary Fig. 5), so only a few sagittal sections pass through it. The power spectrum across sections was therefore unstable and could be dominated by a single strong section. Along its longer posterior-to-anterior axis, power was also distributed across several wavelengths rather than concentrated at one, unlike in the earlier areas. Peak power alone would therefore be misleading in IT. Instead, peak concentration was calculated as the fraction of in-band power carried by the single strongest wavelength: C = P(λ_peak) / Σ P(λ), where the sum runs over wavelengths in the 2D OD band and C lies between 0 and 1. Values near 1 indicate that the power is concentrated at a single domain spacing.

#### Electrophysiology Recording and Neural Analysis

Multiunit activity was recorded with chronically implanted Neuropixels 1.0-NHP probes (IMEC), which carry 4,416 recording sites distributed along a 45-mm shank, of which 384 channels can be recorded simultaneously. The long shank allowed simultaneous recording from early visual areas (V1, V2, V3) through IT. Signals were acquired with SpikeGLX software (Janelia Research) and preprocessed using CatGT, which includes global-average referencing. Activity was quantified as the multi-unit activity envelope (MUAe), computed following previously described methods (Chen et al., 2020; Supèr & Roelfsema, 2005). Signals were bandpass filtered (forward-backward Butterworth filter, effectively 6th order, 300–3000 Hz), rectified (taking the absolute value), lowpass filtered at 200 Hz, and down-sampled to 1 kHz. The resulting MUAe provides an instantaneous measure of aggregate spiking activity near the electrode (Brosch et al., 1995; Legatt et al., 1980) and does not depend on an arbitrary spike-detection threshold. Neural signals were synchronized to task data by TTL events, and image-onset event times were determined using photodiode signals. Recording sites were assigned to cortical areas using structural MRI aligned to high-resolution CT scans (i-CAT FLX-V, Dexis, Quakertown, PA), on which the entire Neuropixels probe could be visualized.

During each session the monkey sat in a primate chair 57 cm from a calibrated LCD display (60 Hz refresh) and maintained gaze within a 1° radius of a central fixation point. Eye position was monitored with an infrared camera (ISCAN, Woburn, MA), and trials with fixation breaks were discarded online. The two eyes were stimulated independently using red (Kodak #29) and cyan (Kodak #65A) filters, one over each eye, so that red images were seen only by one eye and cyan images only by the other. The red and cyan filters were fixed within each session and alternated between the two eyes across sessions.

Recordings were performed across many daily sessions in each animal. For the analyses reported here, we concatenated data from sessions with at least 10 reliable channels per area (1–3 sessions per monkey; see Channel selection). This gave 2,173–3,377 trials per monkey for monkey Ca (2,277 trials; 1,136 left-eye / 1,141 right-eye), for monkey F (2,173 trials; 1,080 / 1,093), and for the control monkey P (3,377 trials; 1,687 / 1,690). Across the 170 stimuli, each image was presented a median of 13 times in monkey Ca (range 13–14), 13 times in monkey F (12–15), and 20 times in monkey P (19–20) — on average approximately 15 repetitions per image per monkey.

#### Stimuli presentation

The stimulus set comprised 85 images, each rendered in both red and cyan, giving a total of 170 stimuli. The images included human faces and bodies, monkey faces and bodies, and monkey hands, and synthetic texture patterns at eight spatial frequencies (cycle periodicities; Fig. 6c). These stimuli were chosen to drive neurons across the visual hierarchy, with the texture patterns at varied spatial frequencies engaging early visual areas and object categories engaging higher visual areas. Stimuli subtended 30° of visual angle and were presented in a rapid serial visual presentation (RSVP) stream, each image shown for 167 ms and separated by a 200-ms inter-stimulus interval during which only the fixation point remained.

#### Channel selection

All analyses were restricted to reliable recording sites, defined by a split-half reliability criterion. The MUAs were binned at 5 ms, and the z-scored response was averaged over the evoked window (70–300 ms after stimulus onset) to obtain one response value per trial per channel. On each of 1,000 iterations, the trials for each stimulus were randomly partitioned into two halves, and the mean response to each stimulus was computed within each half, yielding two image-response vectors **r***_A_* and **r***_B_* across the *N* images. Per-channel reliability on each iteration was characterized as the Pearson correlation between halves, *ρ* = corr(**r***_A_*, **r***_B_*). We averaged *ρ* across iterations (*ρ̅*) and applied a Spearman–Brown correction to estimate full-set reliability,

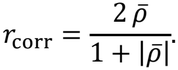

Channels with *r*_corr_ > 0.2 were classified as reliable and retained for all subsequent analyses. As a complementary quality-control check, we confirmed that retained channels showed a stimulus-evoked response above their own baseline. Because a single penetration traverses several visual areas that differ in their preferred stimulus properties, and the stimulus set combined object and texture images, this check verified that adequate evoked drive was present across cortical depth rather than being confined to particular areas or stimulus types. From each channel’s trial-averaged peristimulus time histogram, we computed the mean over the evoked window (*m*_evk_; 70–300 ms) and the mean (*m*_bkg_) and standard deviation (*σ*_bkg_) over a baseline window (30–50 ms) after stimulus onset. We placed the baseline after onset because, with the short interstimulus interval, earlier bins still contain the response to the previous stimulus, and 30–50 ms precedes the visual response latency. A channel was considered to show a reliable evoked response if

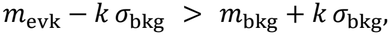

with *k* = 0.25, equivalently if the evoked score

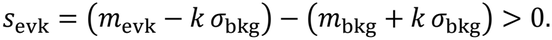

This score was used to assess data quality across depth, and not as an inclusion criterion.

#### Eye preference quantification

For each channel, eye preference was defined as the mean evoked response to right-eye trials minus the mean response to left-eye trials (R−L). To compare monkeys with different response magnitudes, eye-preference signals were normalized by the single largest absolute smoothed preference across all three animals.

Labeling channels as left- or right-preferring by the sign of R−L and then comparing the two groups always produces a difference, even from noise. We therefore used one half of the trials to label each channel and the other half to test the label. Trials were split at random, with the trials for each image, eye and session divided evenly between the two halves. Channels were labeled using one half, and d′ = (μR − μL)/√((σR² + σL²)/2) between the resulting groups was computed from the other half. This was repeated with the halves swapped and averaged over 100 random splits (cross-validated d′). Without real eye preference, the expected cross-validated d′ is zero. We also report the fraction of channels whose preferred eye was the same in both halves (50% expected by chance) and the correlation of R−L between halves.

Significance was assessed by shuffling left/right eye labels among trials of the same image within each session, then repeating the full analysis. This was done 1,000 times per monkey. Shuffling within session preserves the filter-to-eye assignment, which was reversed across sessions. P-values are the fraction of shuffles giving a result at least as large as the observed one. The same shuffles were used to test channels individually: a channel was classified as eye-preferring if its |R−L| exceeded the 95th percentile of its own shuffled values, and as binocular otherwise. To test whether the number of eye-preferring channels exceeded chance, we counted eye-preferring channels in each shuffled dataset in the same way.

### Computational model of activity-dependent domain sorting

#### Sorting rule

We modeled cortical map formation as competitive sorting on a two-dimensional sheet of cells, each carrying a binary feature label, following the self-organizing framework for cortical map formation (Kohonen, 1982; Swindale, 1980; Von Der Malsburg, 1973) and our earlier retinotopy-constrained model of V1 (Najafian et al., 2019, 2022). Cells interacted through a difference-of-Gaussians (“Mexican-hat”) filter with a facilitatory center and suppressive surround (Fig. 4a), with surround σ = 2.5 × center σ unless noted. Maps were segregated by swap sorting: on each attempt, two neighboring cells of opposite label were exchanged if the swap lowered the filter-defined interaction energy. Early in sorting, swaps that slightly raised the energy were also allowed, more often when the increase was small, and this tolerance was gradually reduced to near zero as sorting progressed (Metropolis rule with simulated annealing). A swap that raised the energy by ΔE was accepted with probability exp(−ΔE/T), and T decreased geometrically from 0.04 to 0.01 over sorting. Without these occasional uphill moves, sorting stalls in a fragmented map of small, irregular patches that no single swap can improve. Allowing them early lets domains merge and settle at the spacing set by the filter, and reducing the tolerance lets the final layout stabilize. Starting from random binary noise, this rule segregates the sheet into periodic domains within a few iterations (Fig. 4b). Maps were smoothed with a Gaussian for display.

**Figure 4.**
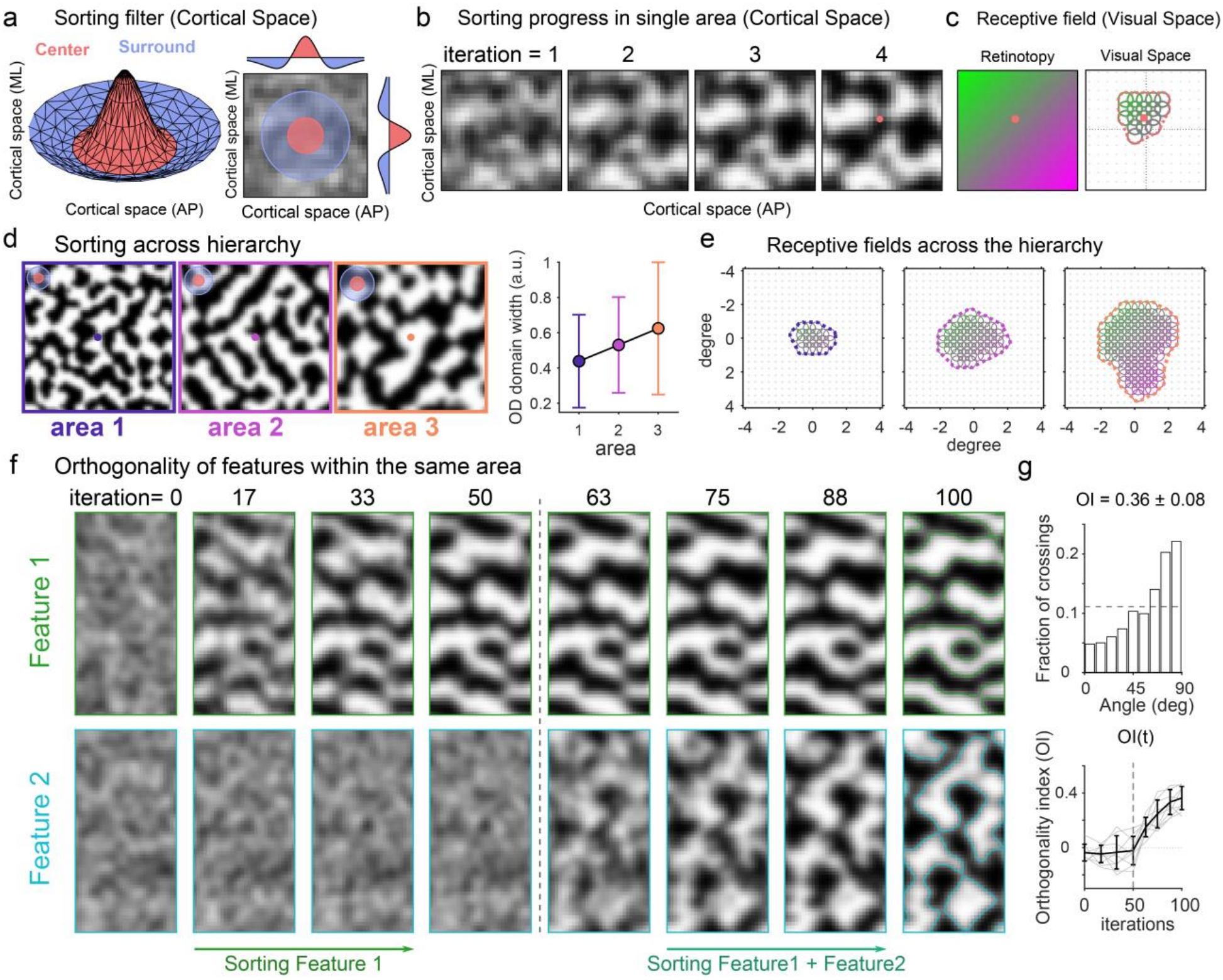
A single activity-dependent sorting rule reproduces induced domains, their coarsening across the hierarchy, and their orthogonality to pre-existing maps. (a) Sorting filter: a Mexican-hat (difference-of-Gaussians) filter with a facilitatory center (red) and a suppressive surround (blue), shown as a 3D surface (left) and at scale on a binary map with 1D cross-sections (right). ML, mediolateral; AP, anteroposterior. (b) Sorting of a single cortical sheet under this filter: smoothed maps after iterations 1–4, starting from random binary noise. Red dot, for example, cell. (c) Each cell carries a retinotopic label (left, green–magenta positional code) and receives a fixed set of afferents; the example cell’s receptive field (right) is the envelope (dotted outline) of its inherited retinal ganglion cell (RGC) receptive fields (circles, colored by retinotopic position). (d) Feedforward hierarchy: each area is sorted by a filter scaled to its input receptive-field size (top left of each map). Domain width (mean ± SD) increases across areas. (e) Receptive fields of a matched patch in each area (9 afferents per cell per stage). RGC convergence broadens receptive fields, and hence the sorting scale, at each stage. (f) Two features sorted on one sheet, with no term coupling them. Feature 1 (green) is sorted alone for iterations 0–50. Feature 1 and Feature 2 (cyan) are then sorted together for iterations 50–100. Final borders are overlaid at iteration 100. (g) Top, fraction of Feature 1–Feature 2 border crossings per 10° angle bin at iteration 100, pooled over 10 seeds; dashed line, uniform expectation. Orthogonality index = 0.36 ± 0.08 (mean ± SD across seeds; 0, random; 1, all orthogonal); permutation p = 5.0 × 10⁻³. Bottom, orthogonality index across iterations (mean ± SD across seeds; dashed line, onset of Feature 2 sorting). the orthogonality index rises only once Feature 2 sorts. Additional seeds are shown in Supplementary Figure 7.

#### Hierarchical model

We modeled three successive cortical sheets (“areas 1–3”), each 60 × 60 pixels at 70 µm/pixel (∼4.2 x ∼4.2mm), with a fixed retinotopic magnification of 8°/60 pixels. Each cell carried a retinotopic label (Fig. 4c, left). Feedforward connectivity was explicit and fixed before sorting. Each area-1 cell connected to their 9 nearest retinal ganglion cells (RGCs). Each cell at later areas received 9 afferents sampled from the prior area, from a 3 × 3 neighborhood around the cell’s original (label) position with Gaussian jitter (σ = 1 pixel). Each cell’s receptive field was defined as the concave-hull envelope of the receptive fields of all RGC inputs (Fig. 4c, right). Receptive fields were computed for a matched 3 × 3-pixel central patch (Fig. 4e) and for single example cells in absolute visual coordinates (Supplementary Fig. 6b); RGC circles were colored by a two-dimensional retinotopic code. Each sheet was sorted for 40 sweeps (Supplementary Fig. 6a).

#### Two-feature co-sorting model

We modeled a 60 × 30-pixel sheet of V2 at 70 µm/pixel (∼4.2 × 2.1 mm), with its long axis parallel to the V1/V2 border. Each cell carried two binary features, Feature 1 (F1) and Feature 2 (F2). Sorting ran in two phases: Phase 1 (iterations 0–50): only F1 was sorted, under an anisotropic filter whose surround was elongated parallel to the border (center σ = 3 × 3 pixels; surround σ = 3 × 6 pixels) (Najafian et al., 2019). Phase 2 (iterations 50–100): F1 and F2 were sorted together, with F2 under an isotropic filter (center σ = 3 pixels; surround σ = 7.5 pixels). Swaps used the same energy function as the hierarchical model, extended to two features. For each proposed swap between neighboring cells, we summed the energy changes of the features being sorted: F1 alone in phase 1, and F1 and F2 with equal weight in phase 2. The two energies were computed independently and simply summed, so no term linked the two maps.

##### Local orthogonality index

To quantify orthogonality, we measured the angle θ (0–90°) between the gradients of the two smoothed maps (Gaussian σ = 1.5 pixels) at pixels where F1 and F2 borders cross. These were pixels near the 0.25, 0.5 or 0.75 contour level of both maps. The orthogonality index was defined as OI = −⟨cos 2θ⟩, averaged over these pixels. OI is 0 for random crossings, +1 when all crossings are orthogonal and −1 when all borders are parallel. Angle histograms show the fraction of crossing pixels in each 10° bin; the dashed line marks the uniform expectation (1/9). For a null distribution, the F2 map was circularly shifted by a random offset and the analysis repeated (200 shuffles). The model was run for 10 random seeds. OI is reported as mean ± SD across seeds, and significance was assessed by comparing the pooled OI with the pooled null OIs.

##### Spectral orthogonality

As an independent check, we computed the 2D power spectrum of each binary map within the domain wavelength band (500–3,000 µm) at every displayed iteration. The dominant orientation of F1 was taken as the power-weighted mean orientation of its in-band spectrum. For F2, we compared in-band power within ±22.5° of the direction orthogonal to this orientation (P_orth) with power within ±22.5° of the orientation itself (P_along). The orthogonal power index was defined as (P_orth − P_along) / (P_orth + P_along); it is 0 for no bias and +1 when all of F2’s power is orthogonal to F1. The same index computed for F1 itself, with the terms reversed, measured how strongly F1 was oriented. To show where the oriented power lies in each map, the wedge-restricted spectrum was inverse-transformed and its positive lobes overlaid on the map (Supplementary Fig. 8).

### Software

Histology processing, flattening, detrending, FFT and back-projection were implemented in MATLAB (R2024b); volumetric I/O used NIfTI-1. Volume-to-surface alignment and projection used FSL and AFNI/SUMA, 3D Slicer for volume landmark registration.

## Results

### Anti-correlation extends V1 ocular dominance domains beyond the input layer 4

To assess ocular dominance (OD) organization across visual areas, we developed a histological pipeline that reconstructs cytochrome oxidase (CO) patterns from serial sagittal sections (Fig. 1a). Each hemisphere was cut into ∼300 sections spanning the medial-to-lateral extent of visual cortex (Fig. 1a), which were registered and stacked into a three-dimensional histological volume (Fig. 1b). Because each sagittal section runs from V1 to IT, areas at different stages of the hierarchy could be compared within the same section. On each section, we isolated V1, V2, V3/V4 and IT, flattened each area into a map of cortical depth by tangential position, and binarized the periodic CO modulation into alternating eye-specific domains (Fig. 1c–g; Supplementary Figs. 1, 4; Methods). To place these domains in anatomical space, we registered the CO histological volume to the NIMH Macaque Template volume (Fig. 1j) and projected the binarized patterns onto the cortical surface across atlas-defined visual areas spanning V1 to IT (Fig. 1l). As a check on the pipeline, the V1 surface projection produced the expected alternating CO pattern in the middle layers. We then applied the same pipeline to areas that normally lack eye-specific organization.

In V1, OD segregation is normally confined to the geniculate-recipient layer 4C (Hubel & Wiesel, 1977b; LeVay et al., 1975). We asked whether interocular anti-correlated rearing caused OD segregation to emerge in the normally binocular superficial and deep layers. In the experimental animal, periodic eye-specific modulation was present in superficial and middle cortical depth bands (Fig. 1h). The band-pass–filtered signal was phase-aligned across bands, indicating that the superficial modulation was aligned with the OD pattern of the input layer. In the control animal, periodic modulation was weaker outside the middle band. In representative sections, dark–light alternations were visible across the full cortical depth in the experimental animal but faded outside the middle layers in the control (Supplementary Fig. 3). Some superficial modulation was expected in the control, because CO blobs lie along the centers of OD stripes and lose CO activity over the silenced eye (Horton & Hubel, 1981; Wong-Riley & Carroll, 1984). However, because both animals received the same TTX treatment, the difference between them reflects the effect of rearing (see Discussion).

To quantify this effect, we computed the length-normalized OD-band spectral power for each sagittal section and depth band (Methods), averaged it across hemispheres, and compared matched sections of the experimental and control animals separately within each band (Wilcoxon signed-rank test on paired sections, Bonferroni-corrected across the three bands; Fig. 1i, right). In the superficial band, power was higher in the experimental animal (0.37 ± 0.17 vs 0.23 ± 0.10, mean ± SD; n = 51 matched sections; p = 9.5 × 10⁻⁵, Bonferroni-corrected). In the middle band, the difference was smaller (0.51 ± 0.18 vs 0.42 ± 0.17; n = 51; p = 0.013, Bonferroni-corrected). In the deep band, power was low in both animals and did not differ between them (0.08 ± 0.06 vs 0.10 ± 0.08; n = 50; p = 0.15, Bonferroni-corrected). The experimental advantage was therefore largest in the superficial layers, where OD segregation is normally weak. Domain width did not differ between animals in any band (e.g., middle band 491 ± 103 vs 475 ± 90 µm; all p > 0.3, Bonferroni-corrected), so the induced domains retained the spacing of layer 4C.Anti-correlation rearing thus extended eye-specific segregation from layer 4C into the superficial layers. Because the superficial layers are the principal source of feedforward projections to extrastriate cortex, this segregation positions the induced eye-specific signal to propagate up the hierarchy.

### Anti-correlated rearing induces eye-specific domains beyond V1

We next asked whether interocular anti-correlation also induced eye-specific segregation in extrastriate cortex, beginning with area V2. V2 normally contains its own periodic CO pattern, a set of stripes running perpendicular to the V1/V2 border that are unrelated to OD (Hubel & Livingstone, 1987; M. Livingstone & Hubel, 1984; Tootell et al., 1983). Within each sagittal section, we sampled CO modulation along the length of these native stripes, from the V1/V2 border to the V2/V3 border. This allowed us to detect periodicity orthogonal to the native stripes, corresponding to bands running along the V1/V2 border, as predicted for induced eye-specific domains (see model below). We subsequently confirmed this orientation in a two-dimensional analysis.

Applying the same per-section spectral quantification used in V1 (Fig. 1i) showed that, beyond V1, periodic CO modulation was stronger in the experimental animal than in the control (Fig. 2). For each section and area, we computed the length-normalized OD-band power (Methods), averaged across the full cortical depth and hemispheres, and compared matched sections of the experimental and control animals. In V2, per-section normalized power was higher in the experimental animal (0.47 ± 0.22 vs 0.25 ± 0.17, mean ± SD, n = 50 matched sections; experimental higher in 80% of sections; Wilcoxon signed-rank p = 2.7 × 10⁻⁶), with most sections falling below the identity line (Fig. 2b). The difference between animals was larger in V3/V4, where control power was uniformly low and experimental power spanned a broad range (0.46 ± 0.23 vs 0.11 ± 0.05, n = 47; experimental higher in 98% of sections; p = 2.6 × 10⁻⁹, Fig. 2b).

The spatial scale of the induced OD pattern increased along the visual hierarchy (Fig. 2c). We estimated domain width in each section as the half-wavelength of the dominant in-band spectral peak, resulting in 522 ± 100 µm in V1, 654 ± 136 µm in V2, and 686 ± 153 µm in V3/V4 (mean ± SD across sections). The induced domains were therefore wider at successive stages of the visual hierarchy, paralleling prior observations of increasing functional domain scale along the ventral stream (M. J. Arcaro et al., 2019).

Because V2’s normal stripes run perpendicular to the V1/V2 border, a newly induced pattern could be isolated by its orientation. To confirm the orientation of the induced domains in two dimensions, V2 was resampled along its tangential extent, following the curved grey matter from the V1/V2 to the V2/V3 border, and across its depth from pial surface to the grey/white matter border, to produce a flattened, rectangular map (Fig. 3a–e). The resulting map showed a periodic pattern that was consistent across sections. In a representative series of five adjacent sections, the binarized bands aligned from one section to the next (Fig. 3f). Stacking the sections into a composite two-dimensional map showed the bands running continuously across sections parallel to the V1/V2 border and extending from foveal toward peripheral representations (Fig. 3g–h).

This analysis divides periodic CO structure into a native component (T), with stripes perpendicular to the V1/V2 border, and an orthogonal component (||), with stripes parallel to the border (Fig. 3i–j; Methods). The native component was present in both monkeys, corresponding to V2’s normal thick and thin stripe organization. The orthogonal component differed between the experimental and control monkeys. Back-projected onto the flattened cortical surface, the parallel component formed coherent bands in the experimental animal but only sparse, fragmented patches in the control while the perpendicular component was present in both (Fig. 3j). Using the orthogonality index applied to the model (Methods), we next asked whether the borders of this component crossed the native stripes at right angles. In V2, the borders of the induced component crossed the native stripe borders at more orthogonal angles than in the control (OI = 0.64 ± 0.07 vs 0.47 ± 0.29, mean ± SD; Methods), similar to the model (Fig. 4g). The same analysis revealed a similar, albeit weaker, effect in V3/V4. The orthogonal component was present in all three depth bands of the experimental monkey, and its borders crossed the native component at more orthogonal angles than in the control (OI = 0.23 ± 0.13 vs −0.34 ± 0.23, mean ± SD; Methods). Back-projected onto the cortical surface, it formed a coherent banded pattern, whereas in the control it was sparse and fragmented (Supplementary Fig. 5). Anti-correlated rearing thus induced periodic eye-specific modulation in V2, V3, and V4.

### A simple activity-dependent sorting model reproduces the induced domains, their coarsening, and their orthogonality

The rearing experiment revealed three features that a developmental mechanism must explain: (1) eye-specific domains appeared where they are normally absent, (2) they were wider in extrastriate cortex than in V1, and (3) in V2 they ran orthogonal to the normally present CO architecture. We asked whether a single activity-dependent sorting rule could reproduce all three phenomena. We built on the self-organizing map framework developed for V1 cortical domains (Kohonen, 1982; Miller et al., 1989; Obermayer et al., 1992; Swindale, 1980, 1996; Von Der Malsburg, 1973) and on our earlier model of V1 map formation, in which OD patterns arise from local competitive sorting shaped by cortical retinotopy (Najafian et al., 2019, 2022). The sorting interaction is a Mexican-hat (center–surround) filter (Fig. 4a). Two neighboring cells with opposite feature labels swap positions whenever the swap lowers the interaction energy defined by this filter. Starting from random labels, this rule segregates the sheet into periodic domains within a few sweeps (Fig. 4b). Each cell also carries a retinotopic label and a fixed set of afferents, so that its receptive field is inherited from the retinal ganglion cells (RGCs) it connects to through the feedforward wiring (Fig. 4c).

Whereas our earlier models were confined to V1, here we extended the framework across the hierarchy by scaling each area’s filter to the receptive-field overlap of its converging inputs. We modeled three feedforward areas, in which each cell received nine afferents from the prior area. Receptive fields broadened from area to area as RGC convergence onto a matched cortical patch grew, and with them the spatial extent of correlated activity (Fig. 4e; per-cell examples and sorting dynamics in Supplementary Fig. 6). Sorting each sheet with a filter matched to its input receptive-field size produced periodic domains in every area, and their width increased along the hierarchy (Fig. 4d). This qualitatively matched the coarsening we measured in vivo from V1 to V2 to V3/V4. In this framework, domain scale is not intrinsic to each area but follows directly from receptive-field convergence.

We next asked whether the same rule could explain the orientation of the induced V2 patterns (Fig. 4f–g). Our earlier work showed that stripe-like versus patchy ocular dominance patterns can be produced by varying the filter’s anisotropy (Najafian et al., 2019). We therefore first sorted a model V2 sheet with an anisotropic filter elongated parallel to the V1/V2 border (feature F1; Fig. 4f, iterations 0–50). This produced stripes running perpendicular to the border, standing in for the pre-existing stripe compartments of macaque V2 (Horton & Hocking, 1996; M. Livingstone & Hubel, 1984; Sincich & Horton, 2005). We then introduced a second, initially random feature (F2, eye preference under anti-correlation) and sorted both features together with the same rule, with F2 under an isotropic filter (Fig. 4f, iterations 50–100). The stripe map was not held in place: every swap exchanged whole cells, so F1 was free to rearrange, and it continued to be sorted throughout. Nonetheless, F1 remained essentially stable once established, and F2 domains formed within its existing layout.

To quantify the spatial relationship between the two sets of borders, we first measured the angles at which F1, and F2 borders intersected (Methods). We calculated a local orthogonality index (OI) defined as −⟨cos 2θ⟩ over the crossing angles θ (0–90°), where 0 indicates random crossings, 1 indicates orthogonal crossings, and −1 indicates parallel borders. F2 borders preferentially crossed F1 stripe borders at right angles (OI = 0.36 ± 0.08, mean ± SD across 10 seeds; permutation p = 5.0 × 10⁻³; Fig. 4g, top), with significant effects in every seed (p ≤ 0.025; Supplementary Fig. 7). OI remained near zero while F1 was sorted alone and increased only after F2 began to sort (Fig. 4g, bottom).

We next measured orthogonality across the entire map using a spectral measure analogous to the Fourier analysis of the flattened histological map analysis. This quantifies the proportion of F2’s spectral power oriented orthogonal to the dominant orientation of F1 (Methods; Supplementary Fig. 8). During phase 1, F1’s power became strongly concentrated along a single orientation, whereas F2 showed no orthogonal bias (orthogonal power index −0.01 ± 0.09). Once F2 began to sort, its spectral power shifted toward the direction orthogonal to F1, reaching an orthogonal power index of 0.26 ± 0.23 by iteration 100. This increase followed the same time course as the local orthogonality index (Supplementary Fig. 8), although the spectral effect was weaker and more variable across seeds, consistent with orthogonality being strongest where domain borders intersect. Critically, no term in the model explicitly coupled the two feature maps, nor was the pre-existing map constrained during F2 sorting. The orthogonal relationship emerged from the sorting dynamics, as F2 domains formed within an already established F1 layout.

A simple competitive sorting rule therefore accounts for the emergence of novel domains, their progressive widening with receptive-field convergence, and their orthogonality to pre-existing maps. If this rule operates at successive stages, generating progressively coarser eye-specific domains, eye-specific domains should also appear further along in the ventral stream. We tested this in IT both histologically and electrophysiologically.

#### Eye-specific domains extend to the top of the ventral stream

Finally, we asked whether the induced segregation reached inferotemporal cortex (IT), at the top of the ventral stream, where the visual system’s largest functional domains, the category-selective domains for faces and objects, are found. We reconstructed and flattened IT across serial sagittal sections, then used Fourier analysis to test for periodic variation in CO staining across its surface (Fig. 5a-f).

**Figure 5.**
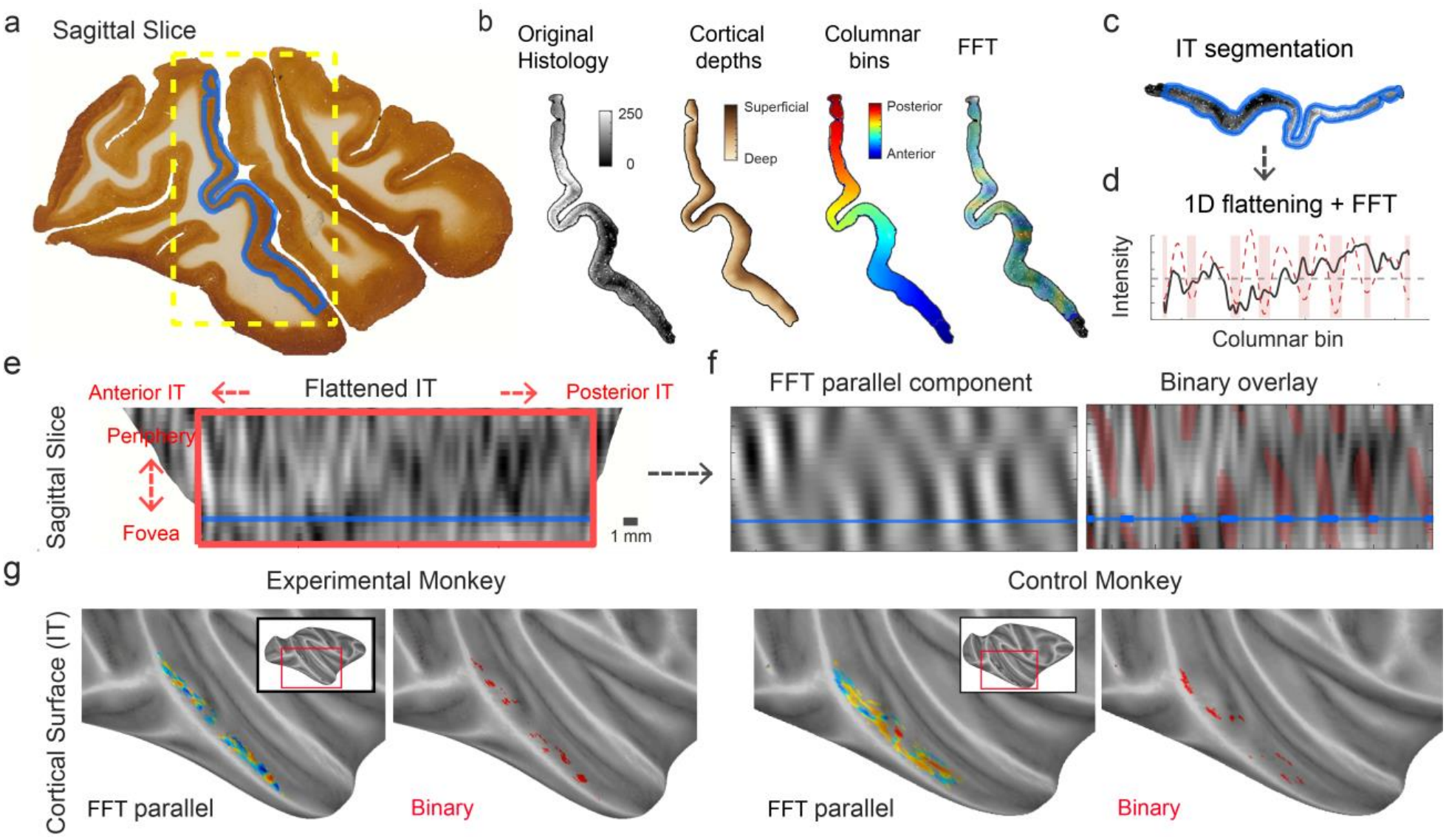
Periodic ocular dominance segregation in the superior temporal sulcus after interocular anti-correlation rearing. (a) CO-stained sagittal section through IT in experimental monkey C. The dashed yellow rectangle IT, and the blue outline traces the cortical ribbon used for flattening. (b) The IT ribbon for the same section shown as native histology (grayscale, intensity 0–250); equivolumetric cortical depth; aligned tangential position along cortical surface; and the parallel Fourier component back-projected onto the cortical ribbon. (c) Segmented IT ribbon (blue outline as in a) with greyscale CO intensity. (d) 1D flattened CO intensity and FFT fit for corresponding IT ribbon. Solid black trace: 1d intensity profile. Red dashed trace: the dominant parallel Fourier component. (e) Flattened CO map generated by stacking the IT ribbons across sagittal sections. (f) Spatial reconstruction of the dominant parallel Fourier component across the IT ribbons (left) and its binarized overlay on the flattened CO map in f. The example slice is marked in blue. (g) The parallel FFT component (continuous, rescaled 0–255) projected onto the inflated cortical surface for experimental monkey C and normally reared control monkey U. For each animal, the component is shown as a continuous map and as a binarized map. Inset thumbnails show the same surface from a similar angle with the IT region outlined.

The experimental monkey showed a coherent banded pattern along IT, whereas the control monkey showed only sparse, fragmented patches (Fig. 5g, Supp. Fig. 9). Because fewer sagittal sections pass through IT than through V1 or V2, the regularity of this pattern was quantified by peak concentration, defined as the fraction of OD-band power carried by the dominant wavelength (Methods). Peak concentration of the orthogonal component was consistently about twice as high in the experimental monkey as in the control, indicating a consistent spatial periodicity.

This difference was also evident within individual sections (Supplementary Fig. 9). Bands in the experimental monkey were elongated and regularly spaced throughout IT, whereas those in the control monkey were shorter and irregular (Supp. Fig. 9a, b). In the experimental monkey, power was dominated by a single wavelength of approximately 3.5 mm, corresponding to a mean domain width of approximately 1.7 mm. In the control monkey, power was distributed across several wavelengths. Back-projecting the dominant component recovered continuous bands in the experimental monkey, but only isolated patches in the control monkey (Supp. Fig. 9c, d). Thus, the interocular anti-correlation induced OD domains as far along the ventral stream as IT. These domains were broader and less sharply periodic than those in V2, consistent with a progressive increase in the scale of functional modules across the visual hierarchy.

### Electrophysiological evidence of induced monocularity in early visual areas and beyond

To test the consequences of interocular anti-correlated rearing physiologically, we chronically implanted Neuropixels 1.0-NHP 45mm long probes in two experimental monkeys reared with daily binocular anti-correlation and one normally reared control monkey (Methods). Each probe was inserted from V1 through V2, V3, into IT along the entire inferotemporal gyrus, and thus spanned both early visual cortex and higher visual cortex (Fig. 6a). To drive neurons across the visual hierarchy, natural images, including faces and hands, and synthetic textures were presented through red and cyan filters, one over each eye, so that each eye could be stimulated during passive fixation (Fig. 6b–c). Eye preference was measured at each recording site as the signed difference between z-scored multi-unit responses to right- and left-eye stimulation.

**Figure 6.**
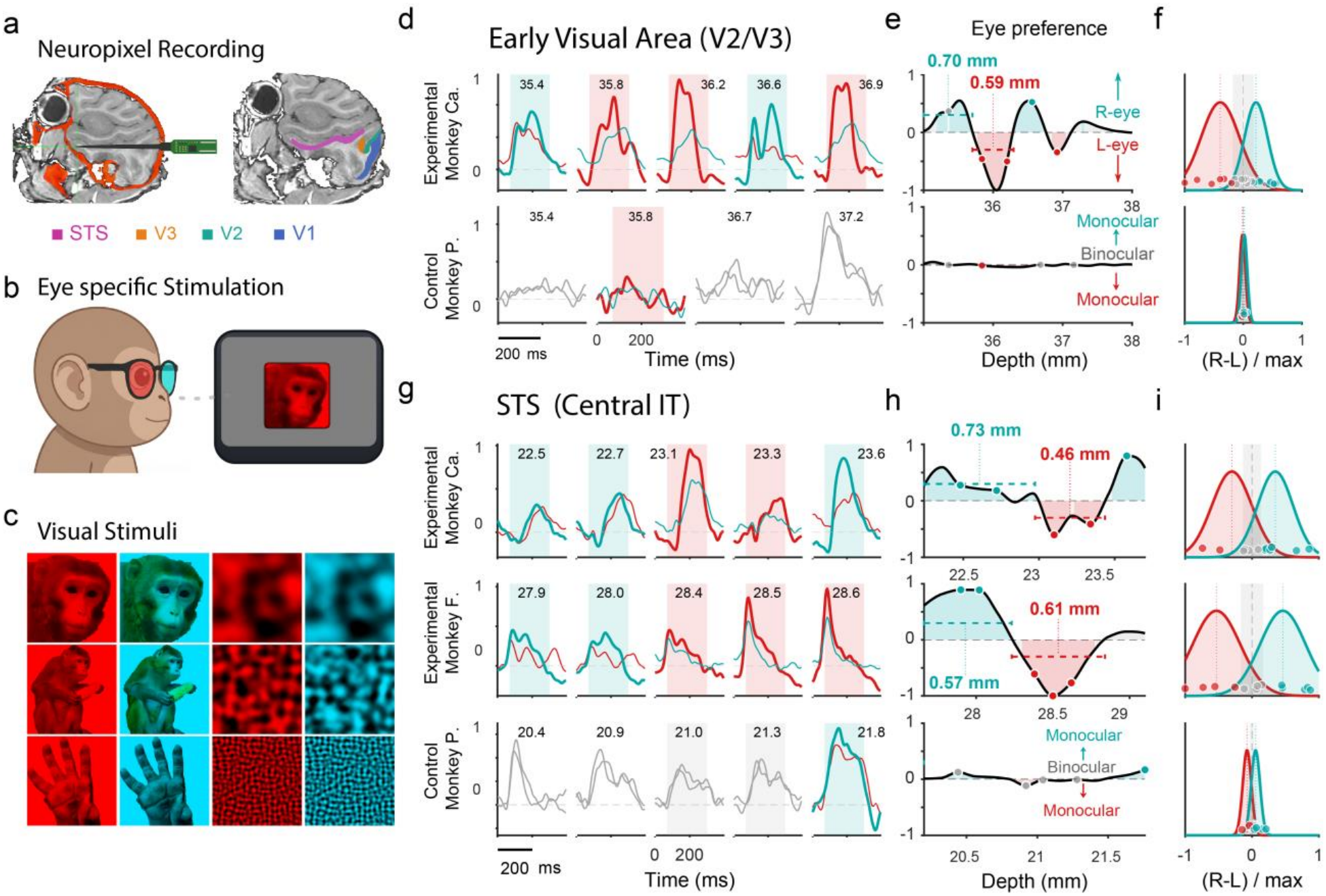
Binocular anti-correlation produces alternating eye dominance in V2/V3 and IT. (a) Chronic Neuropixels probe placement and sampled visual areas in a sagittal MRI section. Red shows the skull from CT imaging, the location of the probe was determined by CT. (b) Eye specific stimulation set-up. Natural images and synthetic textures were presented through red and cyan filters while the animal maintained fixation, allowing the two eyes to be stimulated independently. The filter-to-eye assignment was fixed within a session and reversed across sessions (see Methods) (c) Examples of natural image and texture stimuli rendered in red or cyan channels. (d) Z-scored multi-unit responses along the probe in early visual cortex (V2/V3). Each panel shows left-eye (red) and right-eye (cyan) responses at one recording depth (mm). Background shading indicates dominant eye (cyan = R, red = L, gray = binocular, i.e., |R−L| within the channel’s own trial-shuffle 95% interval). The experimental monkey (top) shows robust alternating eye preference consistent with OD domains; the control monkey (bottom) shows near flat, overlapping responses. Scale bar: 200 ms. (e) Normalized eye-preference index versus probe depth. Cyan/red fills mark R- and L-eye dominant zones; annotated dashed lines indicate the width of the largest right eye (cyan) and left eye (red) zones. **(f)** Dots show individual channels, colored by preferred eye; gray dots are channels not significantly eye-preferring relative to their own shuffle null. The shaded band marks the median per-channel 95% shuffle threshold. Values give the cross-validated d′ and its permutation p (Methods). Curves show Gaussian fits to the L- and R-preferring channel groups. (g– i) Same as (d–f) for central IT). Both experimental monkeys (Ca and F) show clear alternating eye preference (zone widths 0.46–0.73 mm); the control monkey shows no reproducible eye preference.

In V2/V3 of the experimental monkey, eye preference alternated along the probe between right- and left-eye dominance in zones approximately 0.70 and 0.59 mm in width, respectively (Fig. 6d-e). In contrast, the control monkey showed similar responses to stimulation of the two eyes across recording sites, yielding an eye-preference profile centered near zero. To test whether these eye preferences were reproducible, we assigned each channel’s preferred eye from half of the trials and measured the separation of the resulting groups on the other half (cross-validated d′: Methods). In the experimental monkey, eye preference was highly reproducible, with 93% of channels preferring the same eye across independent halves of the data (cross-validated d′ = 2.12 vs. −0.01 under eye-label shuffling, p < 0.001). Moreover, 21 of 27 channels (78%) were significantly eye-preferring (p < 0.001, permutation test). In contrast, eye preference in the control monkey was not reproducible, with only 50% of channels preferring the same eye across independent halves of the data (cross-validated d′ = 0.28, p = 0.19), and only 1 of 18 channels (6%) was significantly eye-preferring, consistent with chance (p = 0.55) (Fig. 6f).

In central IT along the STS, both experimental monkeys showed monocular zones measuring 0.46–0.73 mm (Fig. 6g–h). Eye preference was highly reproducible in both animals, with 93% and 95% of channels preferring the same eye across independent halves of the data (monkey Ca: cross-validated d′ = 2.10; monkey F: 2.66; both p < 0.001). Further, 9 of 13 channels (69%) in monkey Ca and 10 of 13 channels (77%) in monkey F were significantly eye-preferring, (both p < 0.001, permutation test). In contrast, eye preference in the control monkey was not reproducible (48% of channels; cross-validated d′ = 0.56, p = 0.06), and only 3 of 14 channels (21%) were significantly eye-preferring, not more than expected by chance (p = 0.06) (Fig. 6i).

We next compared estimates of eye-specific domain width from the anatomical and physiological measurements. In V2, the estimates closely agreed, at approximately 0.6–0.7 mm by recording and approximately 650 µm by histology. In IT, however, the physiological zones (approximately 0.46–0.73 mm) were narrower than the histological mean domain width (1.7mm). This difference likely reflects how each method sampled the cortex. Histological periodicity was measured tangentially across the flattened cortical sheet and averaged over a posterior-to-anterior extent of IT across which domain size may increase. In contrast, each probe sampled a single one-dimensional track through the inferotemporal gyrus, and zones may be truncated where the track enters or leaves gray matter. Despite these differences in estimated scale, both methods revealed alternating eye-specific domains in IT following anti-correlated rearing that were not observed in normally reared controls.

## Discussion

Anti-correlated binocular experience during early development reorganized eye-specific representations across the macaque visual hierarchy. Cytochrome-oxidase histology showed that eye-specific organization in V1 extended beyond layer 4C into the superficial layers. Induced eye-specific domains also emerged in V2, V3, V4 and in IT, where neurons are normally binocular. High-density Neuropixels recordings in two additional animals reared with interocular anticorrelation confirmed spatially clustered OD domains beyond V1. Rather than retaining the fine scale of V1 OD stripes, the induced domains became coarser at later stages of the hierarchy. Together, these findings show that interocular anti-correlation during development can induce eye-specific domains throughout normally binocular visual cortex, and that the spatial scale of this organization increases along the visual hierarchy.

Controlled-rearing studies have established that ocular organization is highly sensitive to early visual experience. Monocular deprivation creates a persistent imbalance in visual drive between the eyes and shifts the OD architecture of V1 (Hubel & Wiesel, 1970, 1977b). Strabismus leaves both eyes active but disrupts binocular correspondence by presenting conflicting images during simultaneous viewing, resulting in increased monocularity in V2 and MT (Bi et al., 2011; Kiorpes et al., 1996). These studies show that V2 and MT undergo activity-dependent plasticity, but neither tested the effect of balanced, non-overlapping input between the eyes.

Our rearing paradigm addresses this gap by allowing only one eye to view the environment at a time and alternating the viewing eye throughout development. The manipulation temporally separated visual input to the two eyes while keeping cumulative exposure balanced between them. Neither eye was persistently deprived, and the eyes never received conflicting images simultaneously. The manipulation therefore altered the temporal relationship between the eyes without the sustained imbalance of monocular deprivation or the binocular conflict associated with strabismus. Normally, the two eyes’ signals converge beyond layer 4C, and the resulting binocular activity is correlated in superficial and deep layers of V1 as well as across extrastriate cortex. Our rearing manipulation replaced this correlated input with alternating monocular input, and eye-specific organization emerged in superficial layers of V1 and in extrastriate cortex. Ocular segregation is not restricted to the geniculocortical input circuitry where it normally appears.

In superficial V1, this segregation exceeded what monocular TTX alone produces. Because blobs lie along the centers of layer 4C OD stripes and lose CO activity over the silenced eye (Horton, 1984; Horton & Hubel, 1981; M. Livingstone & Hubel, 1984; Wong-Riley & Carroll, 1984), TTX yields superficial periodicity in register with layer 4C even in normally reared animals, as in our control. Because both animals received the same TTX treatment, the stronger superficial periodicity in the experimental animal reflects the rearing, indicating that anti-correlated experience increased the eye specificity of superficial V1.

### Activity-dependent sorting as a general mechanism for domain formation

The emergence of abnormal eye-specific domains as a consequence of interocular anticorrelated rearing can be explained by activity-dependent sorting. During development, inputs with correlated activity stabilize shared connections, whereas inputs with dissimilar activity patterns compete for influence and become spatially segregated (Cline et al., 2023; Hubel & Wiesel, 1965; Najafian et al., 2022).

The only previous experimental induction of a novel eye-specific pattern came from the three-eyed frog experiments. Inputs from a transplanted third eye and the native eye segregated into alternating stripes within the optic tectum, a normally monocular subcortical structure without an ocular dominance map (Constantine-Paton & Law, 1978). Blocking neural activity prevented the competing projections from segregating and disrupted previously established eye-specific bands. Segregation returned when active inputs were restored (Reh & Constantine-Paton, 1985). These experiments established that neural activity is required both to generate and to maintain novel eye-specific organization.

Studies of retinogeniculate development further show that the temporal pattern of retinal activity is critical for both establishing and maintaining eye-specific segregation. Robust segregation was associated with high-frequency bursting synchronized among neighboring retinal ganglion cells, even in the presence of substantial asynchronous activity (Torborg et al., 2005). Conversely, eye-specific projections could segregate normally and later lose their precision when retinal activity became abnormally patterned (Demas et al., 2006). Structured activity therefore provides instructive information that determines which inputs will share territory and which will remain separate. The present findings extend this principle from early eye-specific projections to cortical circuits in which signals from the two eyes normally converge.

The induction of abnormal eye-specific domains in normally binocular cortex raises the possibility that similar sorting contributes to other forms of cortical organization. Intensive training of juvenile macaques on unfamiliar symbol sets generated novel IT domains selectively responsive to the trained shapes (Srihasam et al., 2014). Face-deprivation studies provide complementary evidence, showing that face-selective domains fail to develop in macaques deprived of face experience early in life (M. J. Arcaro et al., 2017; Sharma & Livingstone, 2026). Early visual experience therefore is both sufficient to generate novel domains and necessary for normal domain development. Although eye preference and category selectivity depend on different input statistics, the induced ocular domains provide a tractable model for how structured experience can divide converging inputs into spatially distinct cortical territories. Eye of origin is a binary distinction that can be manipulated during development and measured through histology and electrophysiology. Together, these findings support activity-dependent sorting as a general developmental mechanism through which experience can generate and refine modular cortical organization.

### Domain scale increases along the visual hierarchy

If the same activity-dependent process operates at successive cortical stages, its spatial expression should depend on the circuitry and convergence characteristic of each stage. Functional organization becomes progressively coarser along the visual hierarchy (M. J. Arcaro et al., 2019). In V1, OD stripes, orientation pinwheels, and CO blobs are organized at submillimeter to millimeter scales (Adams et al., 2007; Hubel & Wiesel, 1977a; M. S. Livingstone & Hubel, 1984). Functional stripes for color, orientation, and disparity within V2 are larger than in V1, cycling over several millimeters (Adams et al., 2007; Hubel & Livingstone, 1987; Roe & Ts’o, 1995),. Color- and disparity-selective organization continues into human V3, at a still coarser several-millimeter spacing (Nasr et al., 2016). At later stages, category-selective domains span several millimeters in macaque IT (Tsao et al., 2006) and approximately a centimeter in humans (Kanwisher et al., 1997). This progression could reflect differences in the computations carried out by each type of domain, or developmental constraints of different areas. Alternatively, it could arise from a common activity-dependent sorting mechanism whose spatial scale is determined by similar local circuitry and the extent of input convergence at each level of the hierarchy.

Our rearing manipulation helps distinguish these possibilities because the organizing variable, eye of origin, was the same at every cortical stage. Nevertheless, the induced domains did not retain the fine scale of V1 OD stripes. Domains were approximately 520, 650 and 690 µm wide in V1, V2 and V3/V4, and about 1.7 mm in IT. The histological results overall support an increase in the scale of eye-specific segregation along the hierarchy. Domain scale therefore reflects the stage of the hierarchy at which sorting occurs, and not solely the feature being segregated.

The increasing convergence of visual inputs at successive cortical stages provides one possible explanation for this progression. Receptive fields enlarge along the hierarchy, and neurons pool signals across increasingly broad populations of afferents. If activity-dependent sorting operates locally on these converging inputs, the spatial extent of the resulting domains should increase with the scale of the populations competing. Cortical magnification, intrinsic connectivity, and recurrent interactions may further shape the scale and geometry of organization within each area; however, our results indicate that pooling across levels is sufficient to produce increasing functional scales.

Our model shows that this progression follows if the scale of competitive interaction at each stage tracks the receptive-field overlap of its inputs. Extending our earlier V1 sorting framework (Najafian et al., 2019, 2022) into a feedforward hierarchy, in which each stage’s competitive interaction scales with the receptive-field overlap of its inputs, qualitatively reproduced the measured coarsening of functional domains. The same model also accounts for a geometric feature of the data that would otherwise require a dedicated mechanism: when a second feature sorting was co-evolved within a pre-established stripe domain, the induced OD domains tended to run orthogonally to the stripes, with no interaction term between the two maps. Orthogonality between feature maps is often taken as a signature of dimension-reduction optimization (Durbin & Mitchison, 1990; Kohonen, 1982; Obermayer et al., 1992; Swindale et al., 2000). Our model shows that it can also arise when a single sorting rule acts on a second feature after a first map has formed, with no term coupling the two. This matches the developmental sequence in our animals, in which V2’s stripe architecture predates the induced eye-specific segregation.

These findings provide an experimental example of how experience-dependent organization interacts with intrinsic cortical architecture. We have proposed that experience acts on a map-based organization established early in development, with topography and connectivity shaping where functional specializations emerge (M. J. Arcaro & Livingstone, 2021; M. Arcaro & Livingstone, 2024). Consistent with this view, domains selective for each trained symbol set emerged in reproducible locations across animals despite differences in training order, indicating that experience-dependent domain formation is constrained by preexisting cortical organization (Srihasam et al., 2014). In the present study, the same experimentally imposed distinction between the eyes produced different spatial patterns across the hierarchy. Determining how retinotopy, cortical magnification, receptive-field convergence, and intrinsic connectivity contribute to these patterns will help explain how a common activity-dependent process produces modular organization at different spatial scales.

## Experimental considerations and future directions

Cytochrome-oxidase histology and electrophysiology provided complementary evidence for induced eye-specific organization, but they sampled that organization differently. Histology mapped metabolic differences associated with the active and silenced eyes across cortical depth and surface area. Electrophysiological recordings directly measured local neuronal eye preference along one-dimensional trajectories across the visual hierarchy. The two measurements were obtained from different animals and cortical locations. Their agreement therefore supports the presence of spatially clustered eye preference beyond V1, but it does not establish direct correspondence between individual histological domains and physiological dominance zones.

These sampling differences are particularly relevant to the estimates of domain scale in IT. Histology yielded a mean domain width of approximately 1.7 mm, whereas electrophysiological dominance zones extended approximately 0.46–0.73 mm along the probe trajectories. Histology measured tangential spacing across a flattened cortical sheet. Each probe instead sampled a path whose relationship to the underlying two-dimensional domains depended on cortical folding and probe angle. The anatomical evidence also came from one experimental animal and one control, while the physiological evidence came from two additional experimental animals and one control. The convergence across methods and animals is strongest for the presence of eye-specific clustering, rather than its exact geometry or scale. Larger cohorts and denser physiological sampling would be needed to establish the consistency of domain scale across animals.

The temporal requirements of the effect also remain unknown. The histological animal alternated viewing eyes over seconds and the electrophysiological animals over days, yet eye-specific organization emerged under both schedules. Because alternation schedule, animal cohort, and measurement method varied together, however, the present experiments cannot determine whether switching frequency influenced the resulting organization. Experiments that vary the duration and frequency of alternation while holding other conditions constant would be needed to identify the time window over which developing circuits integrate activity from the two eyes. Longitudinal measurements could further determine when the induced domains emerge and whether they persist after normal binocular experience is restored.

Finally, changes measured beyond V1 could reflect local extrastriate plasticity, altered signals inherited from earlier visual areas, or both. The increase in domain scale and the changing geometry of the patterns across areas are difficult to explain as the unchanged propagation of a fixed V1 map, but they do not directly demonstrate local synaptic sorting. Establishing the local contribution would require measurements that follow the emergence of eye preference across connected areas or selectively alter plasticity at individual stages of the hierarchy.

## Conclusion

These findings support a view in which domain cortical organization emerges through an interaction between structured experience and the intrinsic architecture of the processing hierarchy. Patterns of correlated activity determine how converging inputs are grouped or segregated, while local connectivity, topography, and the extent of convergence shape the spatial scale of the resulting domains. Applying the same eye-specific distinction across successive visual areas revealed both sides of this interaction. A common activity-dependent process generated eye-specific segregation throughout normally binocular cortex, but its spatial expression changed across cortical stages. Similar interactions between experience and cortical architecture may underlie the diverse functional domains found throughout the brain, from the large category-selective domains of higher visual cortex to the music and voice patches of auditory cortex (Norman-Haignere et al., 2015; Petkov et al., 2008) and the action maps of motor cortex (Aflalo & Graziano, 2006). Activity-dependent sorting may therefore provide a general mechanism through which the statistical structure of early experience is transformed into the modular functional organization of cortex.

## Data and code availability

All data and analysis code will be made available upon publication.

## Contribution

Conceptualization: ML, SN, MA. Data collection: ML. Data analysis: SN, MA. Writing: SN, ML, MA. Histology & Imaging: VB, ML, SN. Modeling: SN.

## Acknowledgments

We thank the Harvard Neurobiology Imaging Facility manager Michelle Ocana for slide scanning services and Ofer Mazor and Pavel Gorelik of the Harvard Instrumentation Core. We thank Earl L. Smith III and Li-Fang Hung (University of Houston College of Optometry) for their guidance on the helmet design from which our rearing goggles were adapted.

## Ethics statement

All animal procedures were approved by the Harvard Medical School Institutional Animal Care and Use Committee (IACUC) and were conducted in accordance with the NIH Guide for the Care and Use of Laboratory Animals.

## Supplementary

**Supplementary Figure 1.**
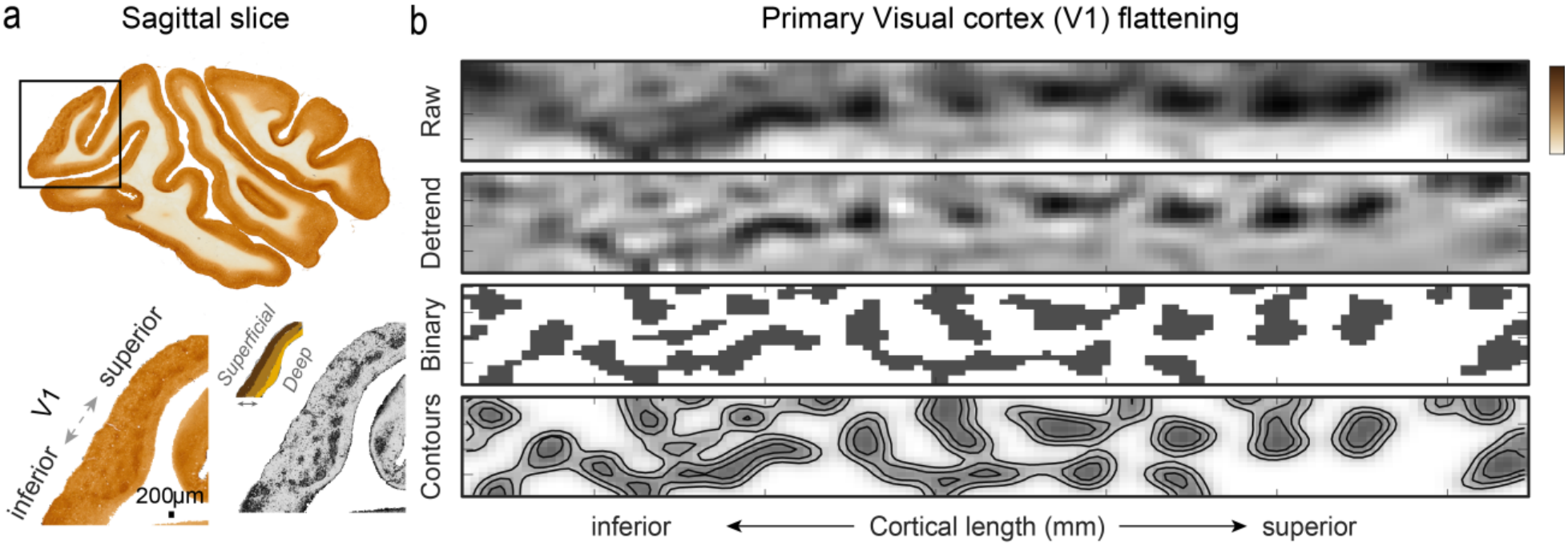
V1 Flattening process. (a) Anatomical localization: sagittal section (CO-stained) with posterior V1 boxed, shown as CO intensity and grayscale images (scale bar, 200 µm), and the cortical strip segmented from superficial to deep (right). (b) Processing of one flattened V1 (tangential axis horizontal, depth vertical): raw flattened CO intensity, detrended map, binarized map, and smoothed map with iso-intensity contours. Cortical length runs from V1/V2 inferior to V1/V2 superior; the grayscale wedge marks superficial-to-deep depth.

**Supplementary Figure 2.**
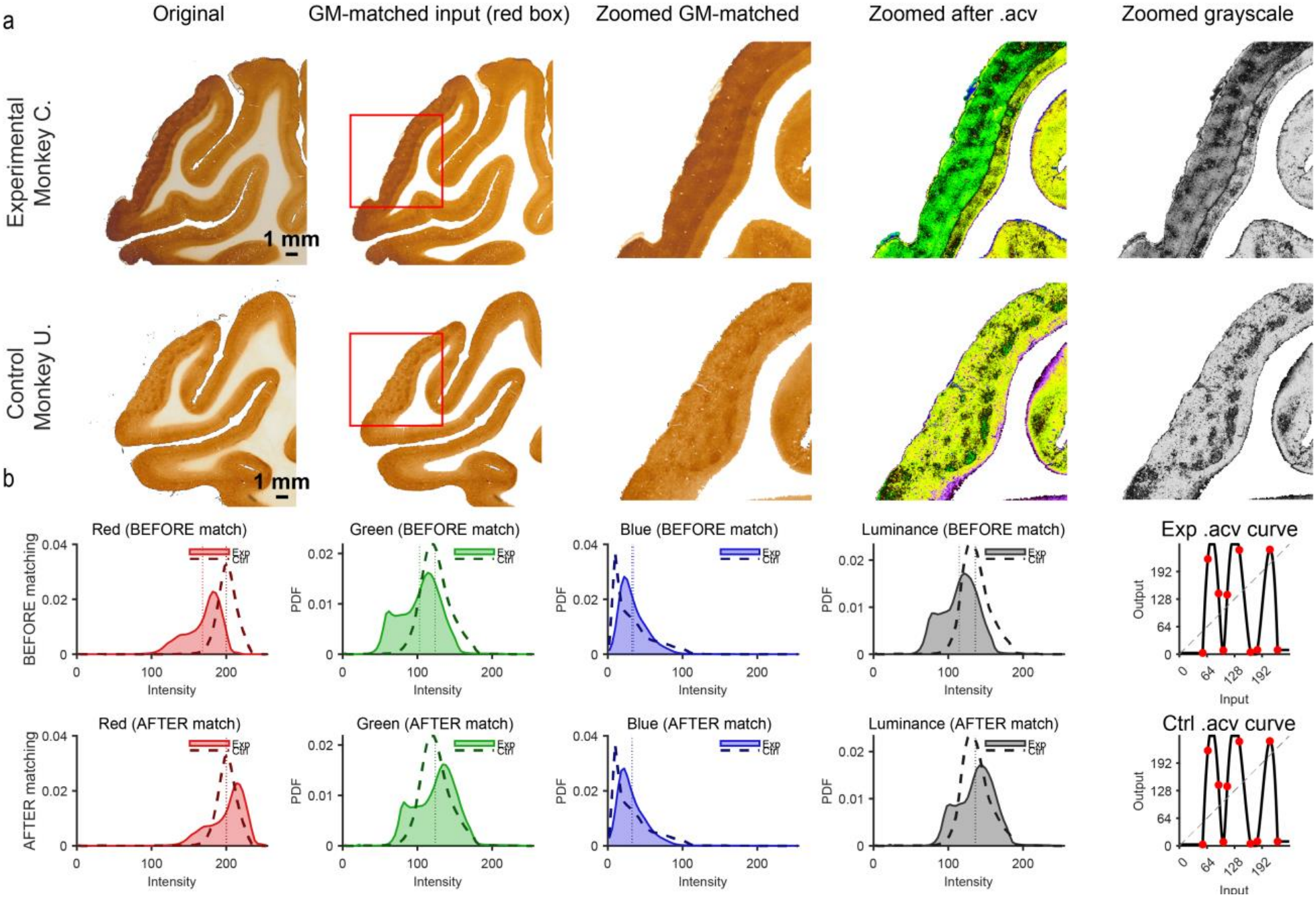
Visualization of CO modulation in V1 of an anti-correlation-reared and a normally reared monkey. Sagittal CO-stained sections through V1 at matched mediolateral levels (right hemisphere); experimental (Monkey C, top row) and control (Monkey U, bottom row). (a) Visualization pipeline, shown left to right in each row. (i) Original section (scale bar, 1 mm). (ii) The same section after gray-matter masking and per-channel mean matching; the red box marks the region enlarged in (iii)–(v). (iii) Enlarged region. (iv) The enlarged region after the non-monotonic .acv transfer curve (see Methods), which reshapes intensity structure and is used for display only. The experimental animal shows alternating bands spanning superficial to deep layers; the control shows no comparable banding. Because the curve was tuned on the experimental animal, this comparison is illustrative; the quantitative comparison is in Fig. 1i. (v) Luminance of (iv), showing that the banding does not depend on the color assignment. (b) Per-channel (R, G, B, luminance) gray-matter histograms before (top) and after (bottom) mean matching; experimental, filled; control, dashed. Matching aligns channel means but not distribution shapes. Far right: the same .acv transfer curve, shown for each animal (control points in red).

**Supplementary Figure 3.**
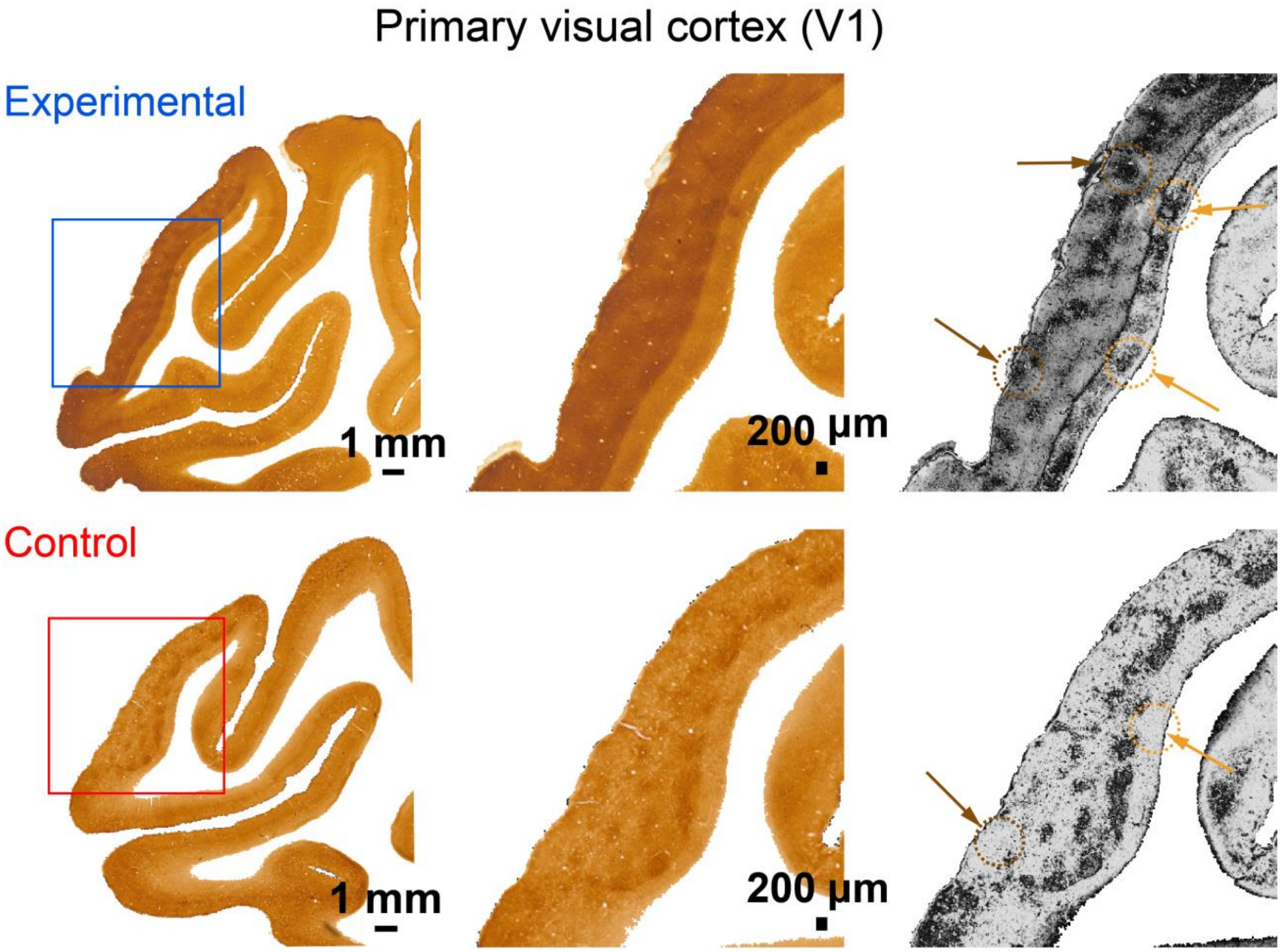
Binocular anti-correlation extends V1 ocular-dominance modulation beyond the geniculate recipient layer. Representative CO-stained sagittal sections through V1 from experimental (Monkey C, top) and control animal (Monkey U, bottom). Left: low-magnification posterior cortex with V1 outlined. Center: magnified CO; right: grayscale showing columnar dark–light alternations across the full cortical depth in the experimental monkey but fading in deep and superficial layers of the control. Scale bars: 1 mm (left), 200 µm (center, right). Arrows and dotted circles indicate the extension of example columns into the deep and superficial layers in the experimental monkey, and their absence at the corresponding depths in the control (light brown = deep, dark brown = superficial).

**Supplementary Figure 4.**
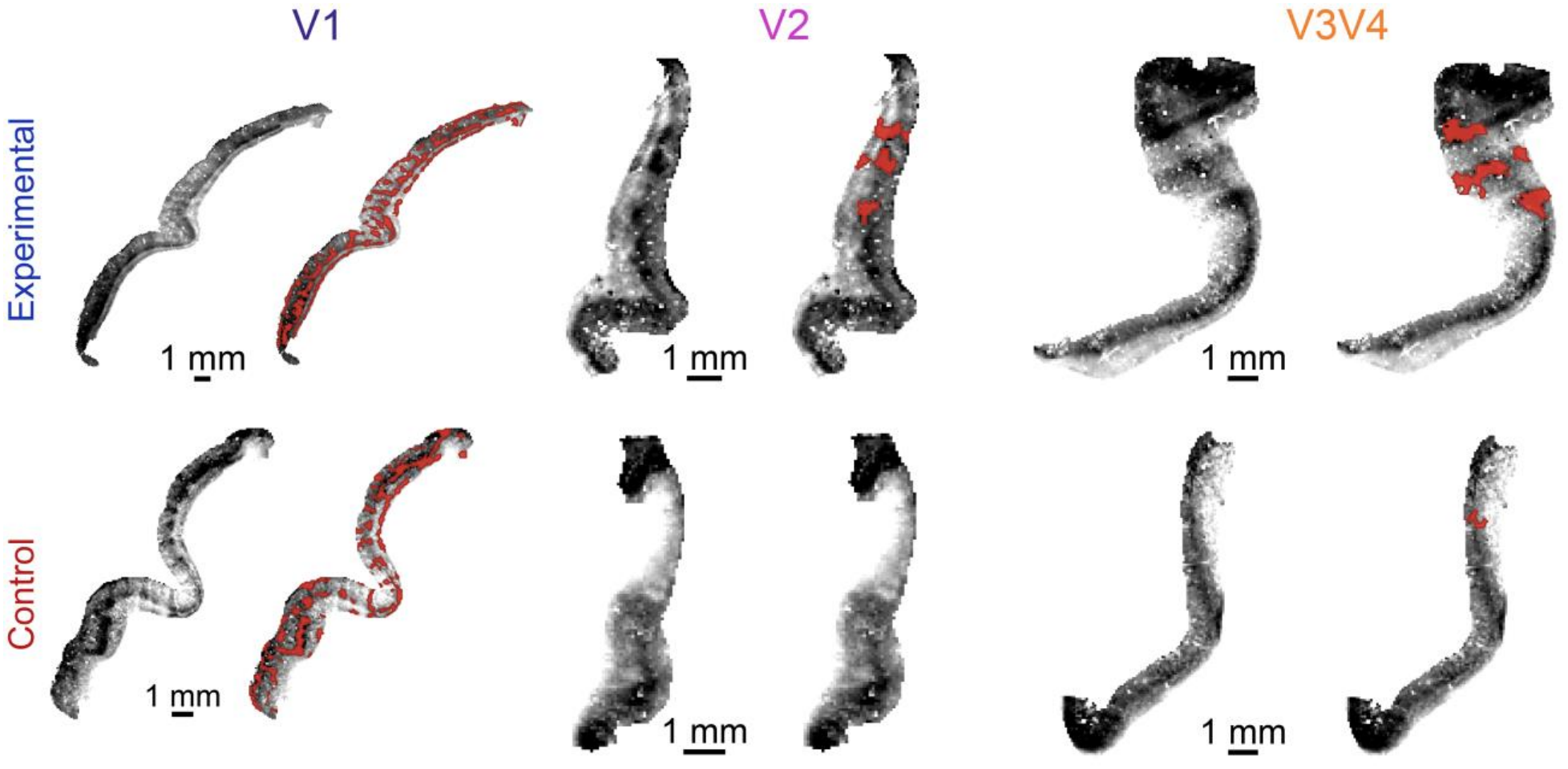
Example histological slices with detected ocular dominance patches across visual areas. Representative sagittal CO-stained slices from the experimental (top) and control (bottom) monkey in V1, V2, and V3/V4. For each area, the left panel shows the raw grayscale slice and the right panel shows the same slice with binarized dark (CO-rich) patches that survived the OD-detection pipeline overlaid in red.

**Supplementary Figure 5.**
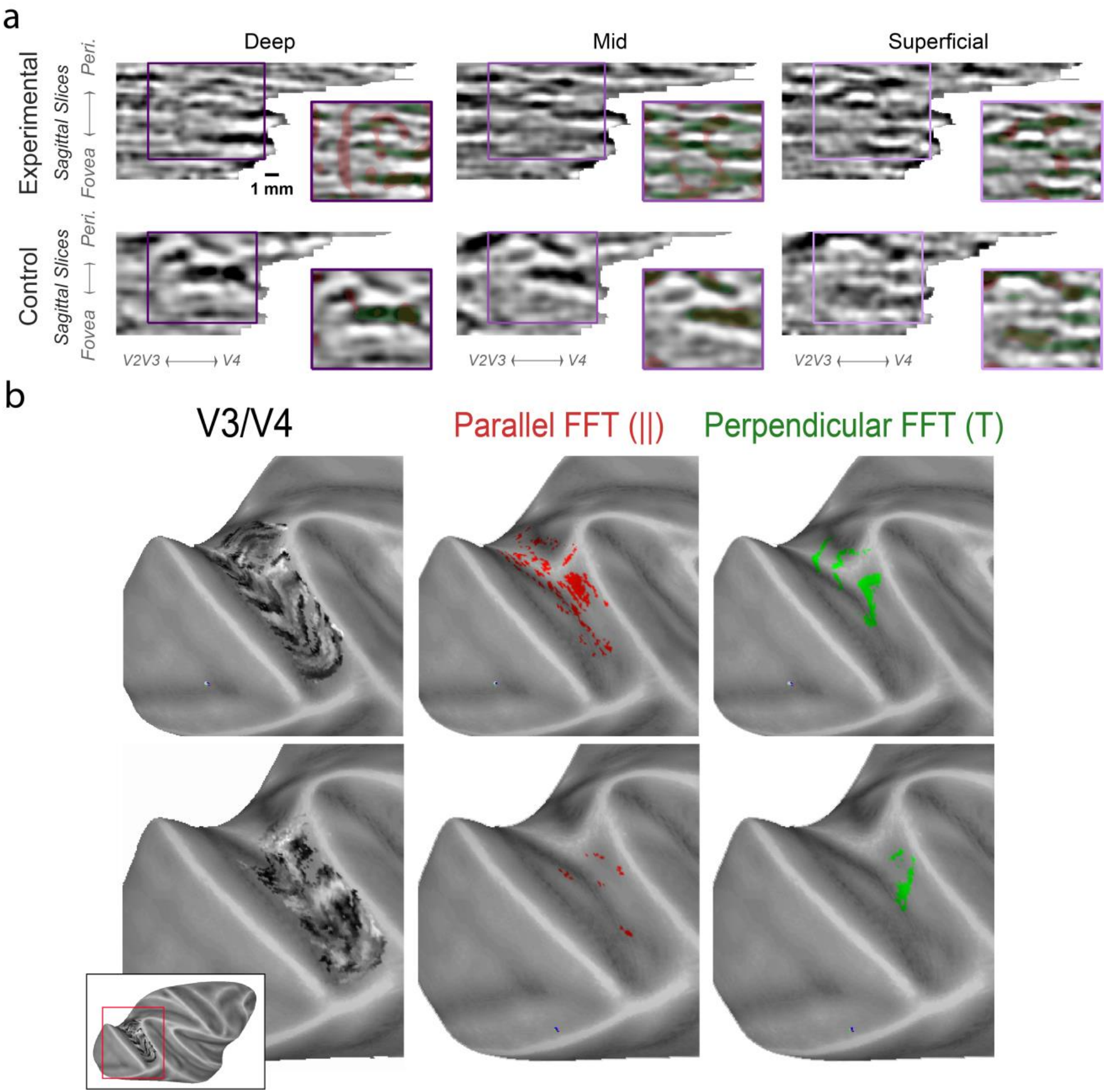
FFT analysis of ocular-dominance (OD) periodicity in V3/V4. Experimental (top) vs normally reared control (bottom), left hemisphere. (a) Flattened V3/V4 region for the deep, mid, and superficial layers (scale bar, 1 mm). Beside each map, the dominant parallel (||, red) and perpendicular (T, green) Fourier components within the analysis window (colored box) are shown as binarized inverse-FFT reconstructions overlaid on the grayscale map. Axes: sagittal slices (periphery–fovea) × cortical position. (b) Parallel (red) and perpendicular (green) components back-projected onto the flattened surface (grayscale CO map). Inset: V3V4 location on the surface.

**Supplementary Figure 6.**
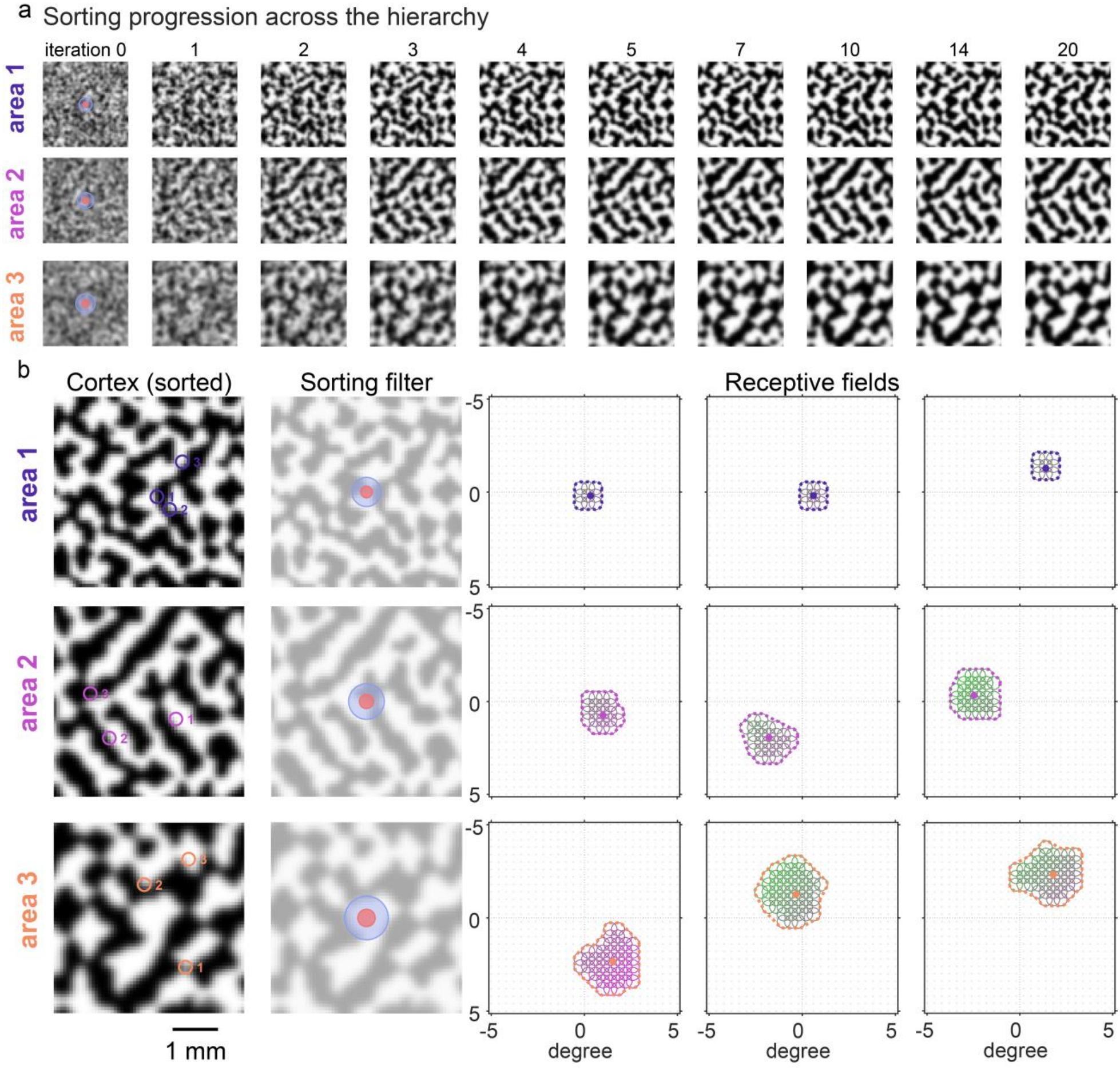
Sorting dynamics and receptive field growth in the hierarchical toy model. (a) Sorting progression. Each row shows one model area (1–3) at increasing numbers of sorting iterations. Each area was sorted with its own Mexican-hat filter, whose size was derived from the receptive field overlap of that layer’s inputs rather than set by hand. Maps are smoothed for display. (b) Receptive fields of example cells. For each area, three randomly selected cells are marked on the sorted cortical sheet (left; numbered circles), the area’s sorting filter is shown on the same sheet (middle), and each cell’s receptive field is plotted in visual space (right). Every cell received 9 afferents per stage (RGCs for area 1), with wiring assigned before sorting and retained as sorting displaced cells. Circles show the inherited RGC receptive fields (σ = 0.35°), colored by retinotopic position (green–magenta code); the dotted outline traces the aggregate receptive field, and the filled dot marks the cell’s retinotopic position. Coordinates are relative to the retinotopic position of the central cortical pixel (0°, 0°; dotted crosshair).

**Supplementary Figure 7.**
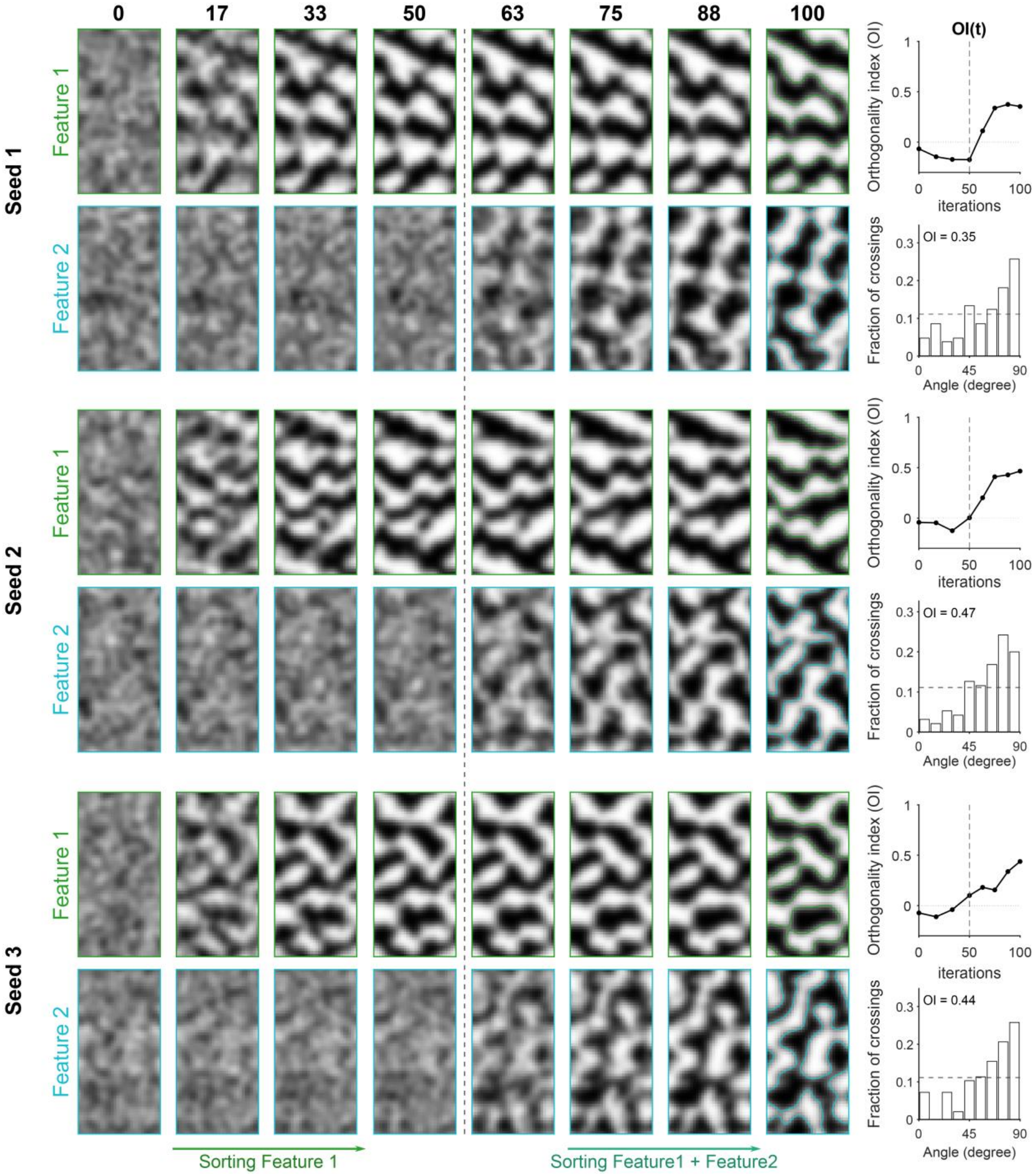
Orthogonality between two feature maps from three example seeds. Each seed is shown as a pair of rows, feature 1 (green) above feature 2 (cyan), with smoothed maps at the iteration shown above each column. Feature 1 is sorted alone for iterations 0–50. Both features are then sorted simultaneously for iterations 50–100, and Feature 1 remains free to rearrange throughout. Final borders are overlaid at iteration 100. Right column, top: orthogonality index (OI) over iterations for that seed (dashed line, onset of Feature 2 sorting; dotted line, OI = 0). Right column, bottom: distribution of Feature 1–Feature 2 border intersection angles at iteration 100 (dashed line, uniform expectation), with the seed’s final orthogonality index. In every seed, the orthogonality index stays near 0 while Feature 1 sorts alone and rises once Feature 2 sorts. The borders then meet preferentially near 90° (OI = 0.35, 0.47, 0.44).

**Supplementary Figure 8.**
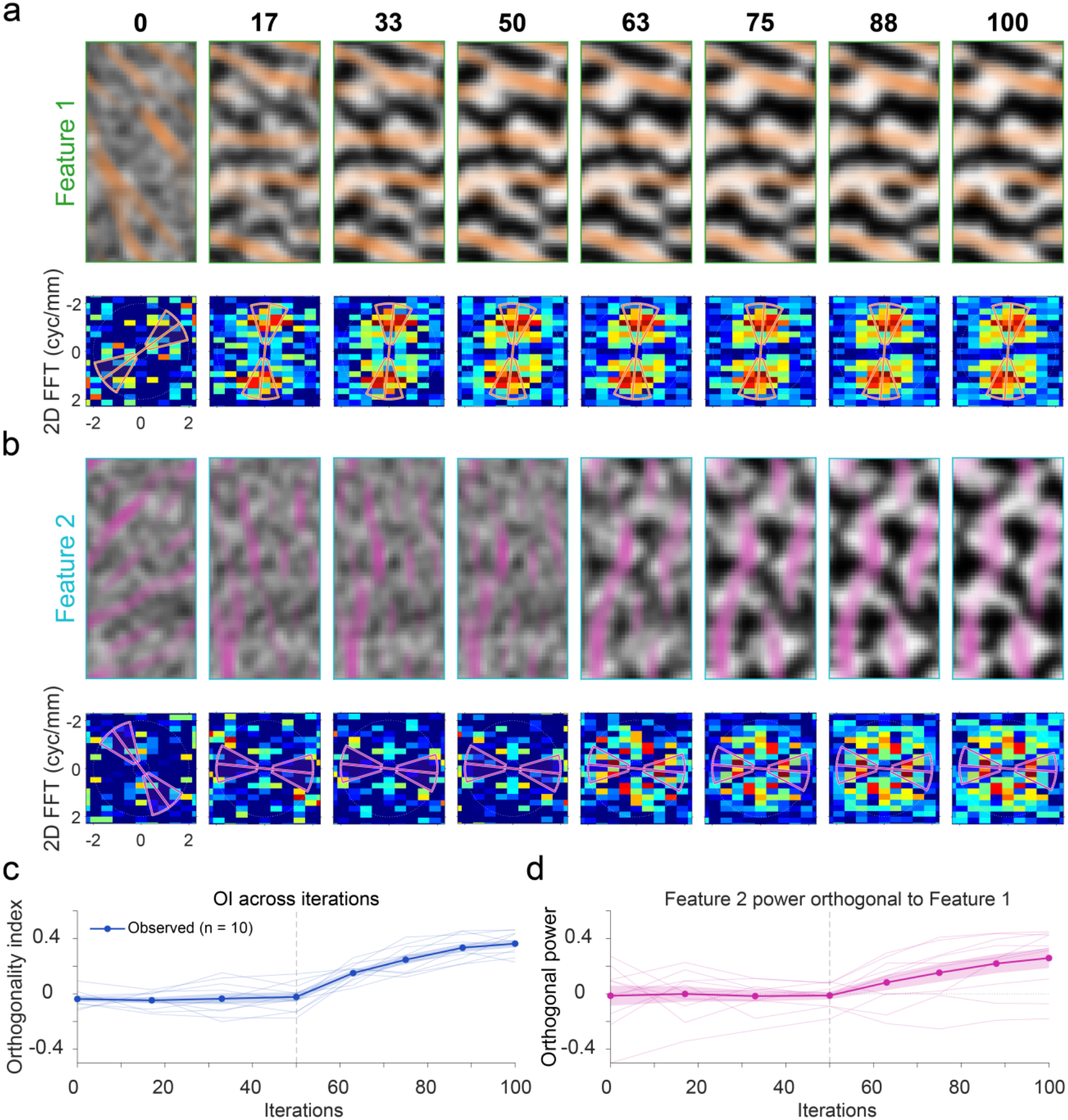
Spectral measure of orthogonality between co-sorted feature maps. (a) Feature 1 maps of one example seed at the iterations shown above each column (top), each with its 2D power spectrum below (bottom; log power, cycles/mm; dotted circles, within selected band). Orange wedges (±22.5°) mark the dominant direction of Feature 1’s in-band power. On the maps, orange shows the back-projected component within this wedge, i.e. where the dominant-direction power lies in the map. (b) Same as (a) for Feature 2. Magenta wedges mark the direction orthogonal to Feature 1’s dominant direction at the same iteration, and magenta on the maps shows the back-projected orthogonal component. Feature 1 is sorted alone during iterations 0–50, and both features are sorted together during iterations 50–100. (c) Orthogonality index (OI) across iterations, computed locally at border crossings. (d) Orthogonal power index of Feature 2: (P_orth − P_along)/(P_orth + P_along), where P_orth and P_along are Feature 2’s in-band power within the orthogonal and aligned wedges (0, no bias; 1, all power orthogonal). In (c) and (d), thin lines show individual seeds, and the thick line and shading show the mean ± SEM (n = 10 seeds). Dashed line, onset of Feature 2 sorting. Both measures stay near 0 while Feature 1 sorts alone and rise together once Feature 2 sorts.

**Supplementary Figure 9.**
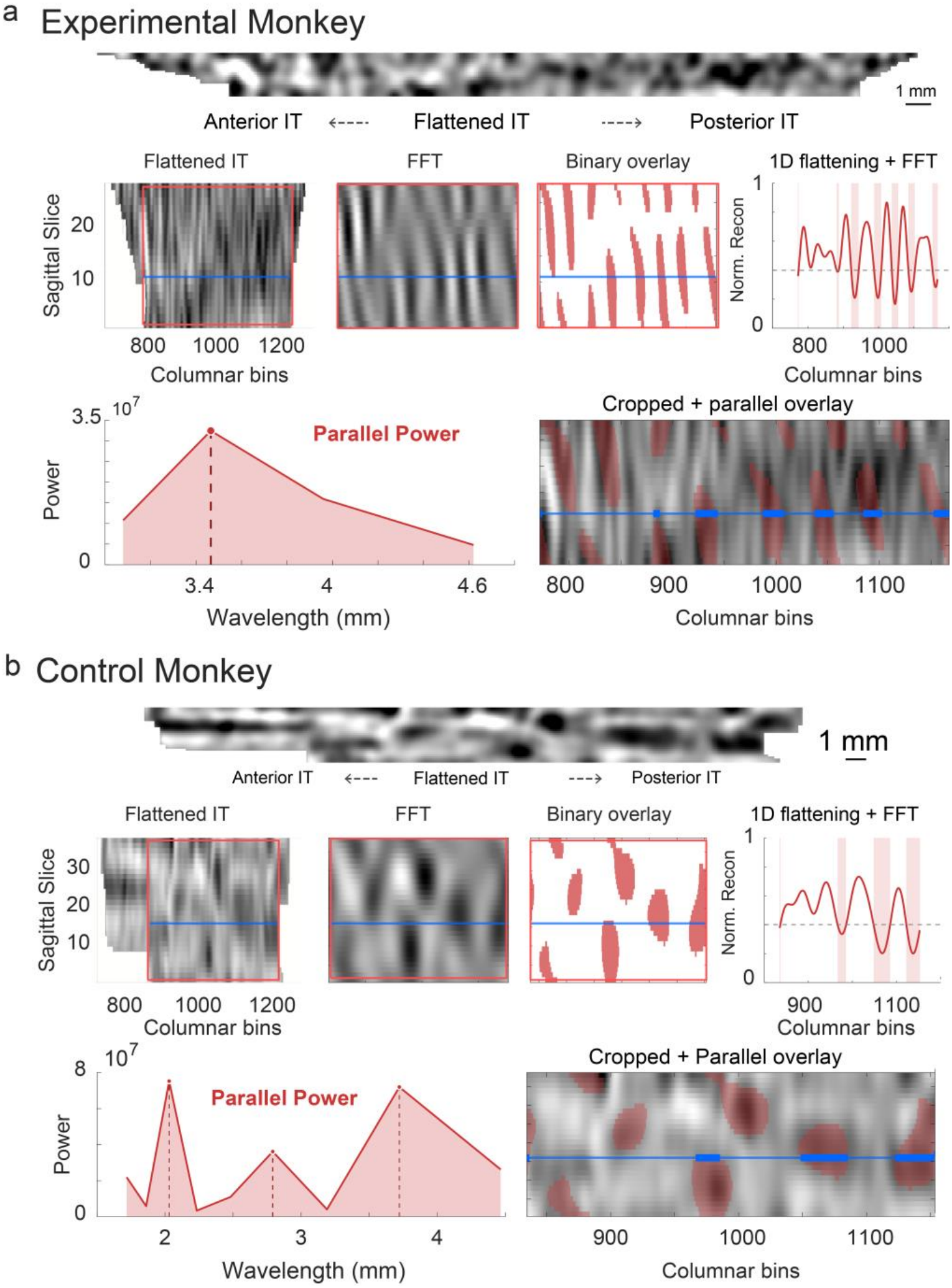
Flattened IT maps and single-slice FFT analysis. (a) Detrended flattened IT histology (grayscale) for the deep depth in the experimental (Monkey C) and control (Monkey U) animal; axes are columnar-bin index (parallel) and sagittal slice (perpendicular). The experimental maps show elongated bands at consistent spacing, whereas the control breaks into shorter, irregularly spaced segments. Scale bar, 1 mm. (b) Single-slice FFT breakdown for the experimental (c) and control (d) animal at the example slice (blue line). Top: 2D map with analysis window (red), the isolated parallel-component reconstruction, its binarization (threshold 0.40), and the normalized 1D profile along the columnar-bin axis (red shading, supra-threshold domains). Bottom: parallel power versus wavelength λ with in-band peaks marked, and the cropped map with the binarized parallel component overlaid (red). In the experimental animal the power is concentrated in one dominant peak that reconstructs into regular bands; in the control it splits across multiple peaks that reconstruct into discontinuous patches.

